# CASCADE: Evidence-Guided Reconstruction for Analytically Constrained Molecular Networking

**DOI:** 10.64898/2026.12.19.773632

**Authors:** Yohann Clément, Isabelle André, Baptiste Riou, Mélanie Nguyen, Xavier Muller, Charlène Bouanchaud, Pierre Lantéri, Jean-Yves Mabrut, Guillaume Rossignol, Sophie Ayciriex

## Abstract

Spectral similarity is central to molecular networking of LC-MS/MS data but does not, by itself, account for analytical background, ion redundancy, or the chemical relevance of individual network connections. Here, we introduce CASCADE, an evidence-guided Python framework integrating analytical feature qualification, independent reconstruction of candidate ion identities, and analytically constrained molecular network construction. CASCADE distinguishes spectral associations, analytically constrained network relationships, and relationships admissible for downstream annotation transfer, while preserving the original experimental evidence supporting individual decisions. Applied to a positive-ion LC-IMS-MS/MS porcine liver dataset comprising 1,196 features, CASCADE excluded 55 blank-associated features and five additional features lacking MS/MS spectra and consolidated the remaining 1,136 ionic features into 993 representatives. Comparison with GNPS-IIMN on identical source feature identifiers yielded an ion co-membership Jaccard index of 0.212. The complementary value of ion mobility was illustrated by resolving two ionic populations with nearly identical neutral masses and co-eluting protonated ions but a 4.45% difference in collision cross section. The spectral supernetwork contained 1,367 edges, of which 1,142 were retained in the primary network, with the remaining 225 preserved for inspection. Comparison with GNPS-FBMN on identical representative feature identifiers revealed substantial network reorganization, with 672 shared, 470 CASCADE-specific, and 414 GNPS-specific edges, alongside the reconnection of 66 matched GNPS singletons (including 62 native GNPS singletons), while 80 previously connected representatives became isolated. Retrospective fragmentation-marker analysis revealed family-dependent changes in network connectivity, including increased numbers of edges sharing polyether-, cholane-, and PE/LPE-like fragmentation signatures. For acylcarnitine-like signatures, 48 of 70 supernetwork edges were retained; the 22 separated edges remained available for inspection of potential homologous relationships. CASCADE provides a clear computational framework for reconstructing and interpreting molecular networks through the integration of complementary analytical evidence, while maintaining the distinction between spectral connectivity, candidate molecular relationships, and structural identification.

## Introduction

In untargeted LC-HRMS/MS, a detected feature is not necessarily a distinct molecule. Adducts, isotopologues, multimers and in-source fragments can generate multiple observations of one compound, whereas incomplete analytical separation can obscure distinct species [1–2]. The definition of network nodes and the interpretation of edges therefore depend on the analytical observations underlying spectral similarity.

LC-MS preprocessing tools such as XCMS, MZmine, MS-DIAL and OpenMS provide feature detection, alignment and spectral processing [2–5]. Preprocessing choices influence the resulting feature table [6], while precursor co-isolation can produce composite spectra [7]. Repetitive background signatures, notably those of polyethylene glycol (PEG) and polypropylene glycol (PPG), can form extensive spectral communities [8]. Blank-based filtering [9] can reduce this interference, but exclusions, tentative background assignments and retained observations should remain distinguishable during network interpretation.

Global Natural Products Social Molecular Networking (GNPS) established community-based spectral networking [10]; feature-based molecular networking (FBMN) incorporates chromatographic features and their quantitative information [11], while MetGem provides complementary network construction and visualisation [12]. Ion Identity Molecular Networking (IIMN) incorporates MS1-derived relationships to group candidate ionic forms of the same molecule [1], building on ion-grouping approaches such as CAMERA and RAMClust [13–14]. However, co-elution, compatible mass differences and abundance correlation do not individually establish a common molecular origin, and transitive grouping can merge analytically distinguishable populations.

Spectral edges describe fragmentation similarity, not necessarily common structural identity. A few bridging edges may merge heterogeneous regions, while incomplete fragmentation can leave related compounds disconnected. Recent two-layer networking and molecular community networking approaches address complementary aspects of network organisation [15–16]. Classical similarity metrics implemented in matchms [17] and learned representations such as Spec2Vec and DreaMS [18–19] extend spectral comparison but do not by themselves resolve analytical background or ionic redundancy.

Complementary analytical descriptors are informative when interpreted in relation to the specific hypothesis. Chromatographic co-elution supports candidate ion identities but is not a universal requirement for structural analogues. Ion mobility-derived collision cross section (CCS) can distinguish populations with similar mass and retention time [20–21], although comparability depends on ion form, charge, experimental conditions and uncertainty [22]. Similarly, diagnostic fragments, neutral losses and computational annotation methods such as MS2LDA, MolNetEnhancer, CANOPUS and MetFrag can support chemical hypotheses [23–26], but network membership alone does not establish structural identity [27].

CASCADE addresses three interconnected problems: analytical feature qualification, independent reconstruction of candidate ion identities, and evidence-guided construction of molecular networks. It preserves a spectral supernetwork and an analytically constrained primary network, while assessing annotation-transfer eligibility separately. Original spectra, matched product ions, source-ion membership, analytical flags and decision provenance remain accessible for inspection. We evaluate CASCADE using positive-ion LC-IMS-MS/MS data from porcine liver [28], comparing ion co-membership with GNPS-IIMN and graph connectivity with GNPS-FBMN on matched feature identifiers. Retrospective fragmentation-marker screening examines the chemical implications of network reconstruction instead of comparative structural identification accuracy.

### Implementation

#### LC-IMS-MS/MS dataset and computational workflow

The evaluation dataset was obtained by positive-ion LC-IMS-MS/MS analysis of porcine liver in a perfusion study described in [28]. The aligned MZmine export comprised 1,196 unique feature identifiers and 1,191 centroid MS/MS entries in Mascot Generic Format (MGF), together with precursor m/z, retention time (RT), available ion-mobility descriptors and sample-wise peak areas. The 99 injections comprised 85 liver-sample injections, six injections of a pooled quality control (QC) and eight procedural blank injections. The five features without an exported MS/MS spectrum were 634, 919, 966, 4496 and 14526. The MGF records positive-ion CID spectra and a collision-energy field of 20.

CASCADE is implemented in Python with a Streamlit interface and a shared command-line computational core. The Build stage combines analytical qualification, independent ion-identity reconstruction, representative selection and spectral-network reconstruction. Both the spectral supernetwork and primary graph are retained for chemical investigation. Complementary topology and annotation tools operate downstream on the resulting graph (see Complementary network-exploration and annotation tools). The graph comparison reported here was generated by a command-line Build using this release and the original MZmine CSV/MGF inputs (Figure 1).

**Figure 1.**
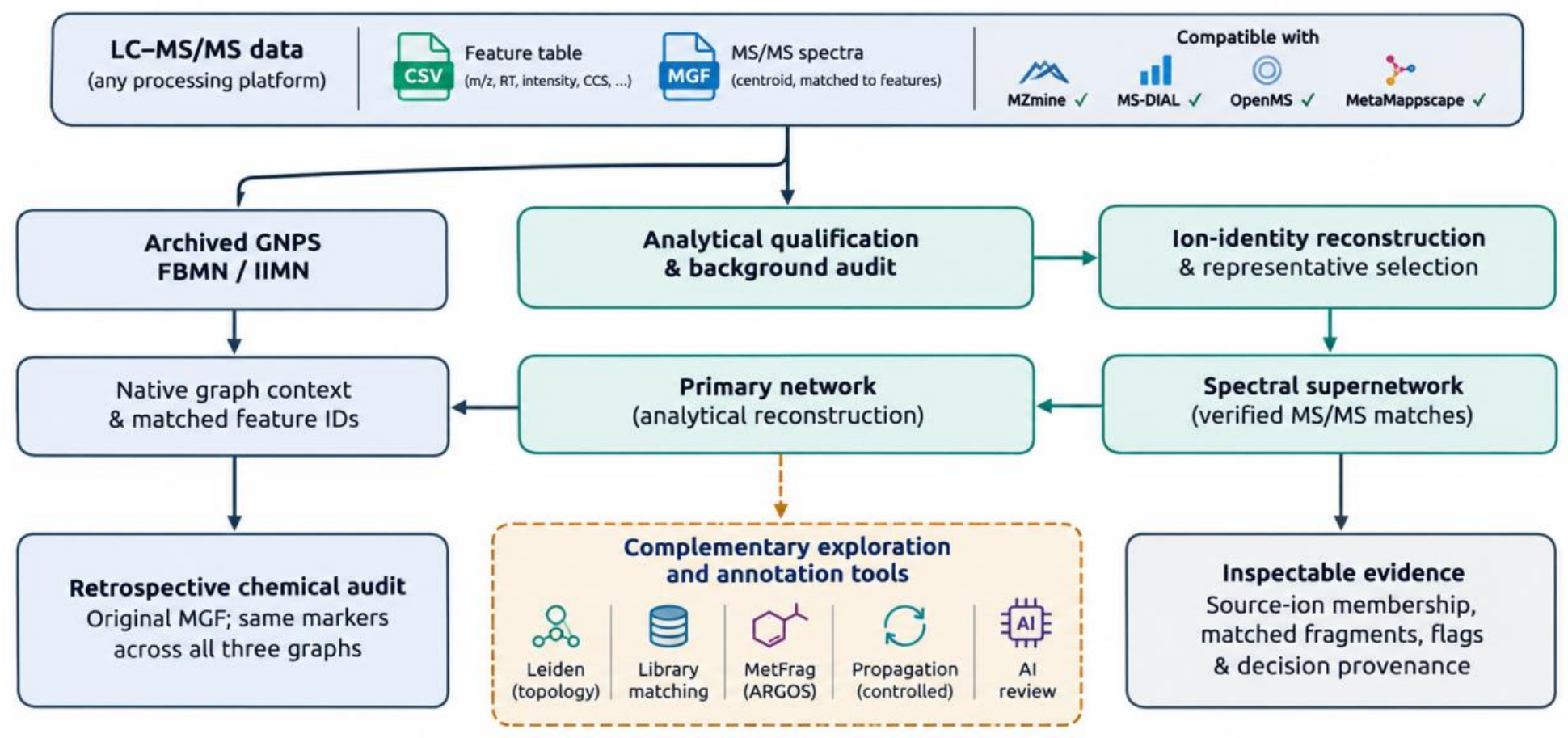
Overview of the analytical evidence-guided molecular networking workflow implemented in CASCADE and its comparison with archived GNPS networks. The core CASCADE workflow integrates analytical qualification, background auditing, ion identity reconstruction, and representative ion selection to generate a spectral supernetwork based on verified MS/MS matches and an analytically constrained primary network. Comparative evaluation with archived GNPS-FBMN and IIMN networks is performed using native graph contexts and matched feature identifiers, complemented by retrospective chemical marker screening of the original MGF file. Source-ion membership, matched fragments, analytical flags, and decision provenance remain accessible throughout the workflow, ensuring evidence traceability. Complementary network exploration and annotation tools, including topological analysis, spectral library matching, *in silico* annotation, annotation propagation, and AI-assisted review, are available downstream but do not contribute to the construction of the evaluated networks.

Input feature tables are normalized by a format-specific adapter supporting MZmine, XCMS, MS-DIAL, MetaboScape and generic tabular exports. RT is expressed in minutes, *m/z* in daltons per elementary charge, and experimental CCS in Å². Feature identifiers, including an explicit mapping to internal identifiers, when necessary, are retained. The association of an MGF spectrum with a feature requires an exact source identifier and agreement of the precursor mass within the larger of 0.02 Da and 25 ppm. An inconsistent mass-identifier association is rejected; spectra are not assigned by nearest precursor mass or by file order. The normalized input files, identifier mapping and SHA-256 import manifest provide the basis for subsequent analyses.

#### Experimental collision cross section (CCS) integration

Experimental CCS is imported before ion grouping and network reconstruction. The feature-table CCS field (e.g., row CCS in the MZmine export) is used preferentially when finite and strictly positive. If no valid value is available, the explicitly recorded CCS or CCS_A2 field in the corresponding mass-checked MGF entry is used. Values absent from both sources remain missing. CCS is not estimated from precursor m/z, inferred from another member of the ion group or replaced by a library value. Inverse reduced mobility (1/K₀) remains a separate measured descriptor and is not converted into CCS without calibration.

When both sources contain valid measurements, their discrepancy is expressed as a symmetric relative difference:

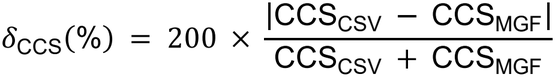

A discrepancy exceeding 2% is flagged as an import inconsistency; the original measurements and their provenance remain available, and the CSV value is retained. This import threshold is distinct from thresholds governing the comparability of ionic populations. The corrected experimental value, its source and conflict flag are carried into the ion inventory, representative node, GraphML and workbook. The same experimental value is accessible in the CCS review interface even when a structural candidate or reference CCS is unavailable. Thus, experimental measurements, reference lookup and optional prediction are treated as three different data types.

#### Analytical qualification, spectral cleaning and background screening

Sample, blank and pooled QC peak areas are used to qualify features prior to network construction. The default minimum ratio of mean sample to mean blank intensity is 5. In this evaluation, features were excluded when their mean peak area across the 85 sample injections was less than five times the mean across the eight blanks; a zero blank mean did not trigger exclusion. QC repeatability is reported separately (default coefficient of variation threshold 30%, with at least three detected QC observations). A QC flag is not an automatic designation of chemical contamination. Optional additional input-quality filtering and contaminant quarantine are disabled in the default Build configuration. If applied, the criteria and excluded identifiers must be recorded.

Background screening combines blank-associated exclusion with a curated mass list derived from Keller et al. [29]. Exact-mass agreement with a listed background ion (default absolute tolerance 0.005 Da) produces a suspect flag, not proof of contaminant identity. Polyether-like fragmentation is examined through repeat intervals of 44.026 Da (PEG), 58.042 Da (PPG) and 22.013 Da (doubly charged PEG), with the configured ladder-length, mass-tolerance and intensity criteria. The default ladder parameter is three. Suspected drug/xenobiotic signals are recorded separately and retained; a mass match or generic fragment is insufficient to confirm their identity.

The default spectral-cleaning procedure retains pure-polymer-like spectra, while optional peak editing of mixed spectra is controlled by independent contamination evidence and safeguards against removal of precursor-proximal and diagnostic ions. Raw centroid peak arrays and precursor metadata are preserved and cleaned spectra and peak-level decisions are audited separately. A positive-ion mass-bias estimate based on the configured reference list may be applied consistently to feature and spectral precursor masses; negative-ion Build does not apply this positive-mode correction. These operations do not supply a chromatographic peak-shape or precursor-purity measurement if the upstream processing did not export it.

For network similarity only, the cleaned spectrum is further filtered with the local top-six peak window (±50 Da) and exclusion of product ions within ±17 Da of the precursor, both adjustable. The full cleaned spectrum remains separate for library matching, fragment-rule review and structure ranking. Counts of excluded features, edited peaks, background suspects and limited-quality spectra are not interchangeable or additive.

#### Independent ion-identity reconstruction and representative selection

CASCADE v2.0.6 reconstructs ion identities independently of the MZmine IIMN assignments. Imported adduct labels, correlation-group information and neutral-mass proposals are retained for audit but do not determine the scientific grouping. Candidate relationships are inferred from measured RT, precursor mass differences, plausible adduct or isotope combinations and MS1 peak-area profiles. For a candidate ion containing n neutral units of monoisotopic mass M, with charge z, ion-form mass contribution *Δm*_ion_ and k additional ¹³C substitutions, the expected mass-to-charge ratio is:

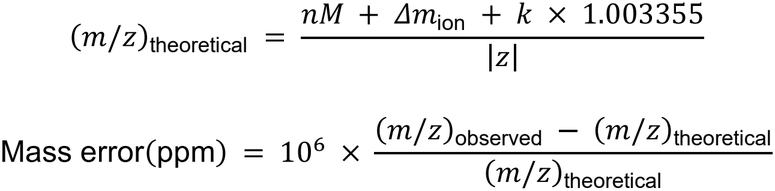

The initial grouping uses a default RT tolerance of 0.03 min, an absolute mass-difference tolerance of 0.008 Da and compatible neutral-mass hypotheses. Isotope mass intervals are handled explicitly. Pearson correlation of sample intensities is required when sufficient sample columns are available (default minimum five columns; correlation threshold 0.70, also 0.70 for low-intensity ions by default). The low-intensity threshold is 2,000. Missing correlation is not automatically considered positive evidence. An optional kinetic-profile correlation is disabled by default. Candidates adduct assignments are subsequently audited with a nominal mass tolerance of 10 ppm and an absolute tolerance parameter of 0.008 Da.

Grouping is assessed for incompatible mobility-resolved populations using the configured 2% relative CCS threshold. Only analytically comparable ionic forms may generate a mobility contradiction. Different adducts need not have identical CCS; if comparable CCS is absent, recorded inverse reduced mobility can be considered instead, without counting both descriptors as independent evidence. Complete-link compatibility prevents a transitive sequence of ion relationships from merging discordant populations. Final condensation operates across the eligible ion population and uses a 0.05-min RT tolerance with local ion-identity and neutral-mass compatibility. Separate ionic populations are not automatically asserted to be distinct covalent structures.

Each candidate molecular entity is represented by one measured feature. For eligible spectra, the quality-guided selection combines a dimensionless MS/MS quality factor Q, normalized sample intensity I and QC term 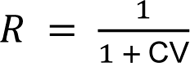, where CV is expressed as a fraction. The base score is:

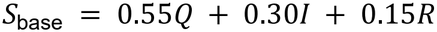

If QC data are unavailable for the group, the weights are 0.65 and 0.35 for Q and I, respectively. If biological detection frequency F is available for the candidate, the final score is 0.88*S*_base_ + 0.12*F*. Usable MS/MS spectra are prioritized. Q incorporates spectral interpretability, significant-fragment count, explained intensity and safety penalties. The feature ID observed precursor mass, RT, CCS, ion proposal and selection evidence of each member remain individually accessible. A representative node is not a confirmed unique structure, and its measured mass or CCS is never substituted for those of other group members.

#### MS/MS supernetwork and analytically constrained primary graph

The Build stage first constructs a diagnostic ion-level spectral graph, then recomputes spectral similarity on the representative spectra after independent ion grouping. Representative-to-representative comparisons are allowed across the initial ion-level components. The classical spectral algorithms use the vendored matchms implementation (version 0.33) [17]; the default engine is ModifiedCosine, with m/z and intensity exponents of 0 and 1, respectively. Alternative spectral engines are available, but their scores are not automatically interpreted as modified cosine. No learned representation is required for the default workflow.

For spectra A and B, product ions are eligible for direct matching when their m/z values agree within the fragment tolerance, or for shifted matching when their difference agrees with the precursor mass difference *Δp*. Each eligible pair is weighted by the product of its intensities. Greedy assignment in descending weight order prevents reuse of a peak. For the set M of assigned pairs, the modified cosine is:

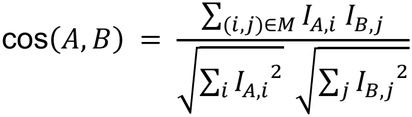

Default network parameters are a fragment tolerance of 0.02 Da, a minimum modified cosine of 0.70 and at least six matched product-ion pairs. Reciprocal top-K filtering retains a link only when both nodes select each other among their ten nearest neighbors; a union policy is separately available. The default maximum spectral-component size is 100; weak links are removed when necessary to enforce the configured limit. Unconnected representatives remain in the graph. The exact direct and shifted peak pairs of classical retained edges are stored with their matching tolerance and verified against the recorded score. Edges without a verified matching trace are flagged as such.

The spectral supernetwork is denoted *G*_super_ = (*V*, *E*_super_), where V contains the representative entities. Within each connected component, discontinuities in sorted RT values define provisional analytical regions, using a default consecutive RT-gap threshold of 0.60 min. This operation is distinct from imposing a universal maximum RT separation on every structural-analogue pair. For potential mobility conflicts, direct comparison requires the same explicitly assigned ion form, near-isobaric precursor mass (10 ppm) and close RT (0.10 min). A relative experimental CCS difference exceeding 2% can separate comparable populations. Missing or non-comparable data do not establish a conflict. Complete-link compatibility and separate review regions prevent ambiguous intermediates from reconnecting incompatible populations.

The primary graph retains eligible spectral links within the analytically assigned regions; links separated by the analytical reconstruction are preserved in the supernetwork and edge audit. The admissibility of a relation for subsequent annotation transfer is recorded separately, including local-context, mobility and polyether-subtype restrictions. Thus, a spectral edge, a retained primary edge and a propagation-admissible path represent different evidence levels. Spectral library searches and structure-based annotation are not used to construct the default Build graph. The network identifier, representative feature ID, source-ion inventory, edge score and matched-fragment provenance are preserved for downstream inspection.

#### Complementary network-exploration and annotation tools

The reconstructed primary graph can be explored at multiple levels, from individual measured ions and matched MS/MS peaks to the internal topology of a molecular family. Optional community detection uses the Leiden algorithm [30] through igraph and leidenalg, with weighted or unweighted edges and either modularity or the Constant Potts Model. Community membership, stability and topological descriptors are exported without altering the primary graph. Where a suitable partition is available, direct fragment matches can be examined for community-specific support. The corresponding parameters and evidence criteria are documented in the Additional file 1 (Supplementary Methods S1).

Complementary annotation tools are available after Build. Experimental MS/MS spectra can be searched against user-supplied reference libraries. A Python implementation of fragmentation principles derived from MetFrag [26], using RDKit, is accessible through the ARGOS interface. This module supports candidate-structure searches, predicted-fragment review and comparison with experimental spectra in their network context. The Python implementation is not assumed to be equivalent to the original Java/CDK engine; the implementation and candidate-review settings are documented in Supplementary Methods S2.

#### Software provenance and evaluation scope

The evaluated software release is CASCADE v2.0.6 with the experimental CCS import hotfix. The analysis provenance comprises the source release, dependency information, input CSV/MGF checksums, run configuration, ion-membership table, GraphML exports and corresponding decision audits. Optional downstream analyses are recorded separately, with the reference-library and candidate-index versions and the fingerprint of the graph under investigation.

For the present evaluation, the unmodified v2.0.6 CCS-corrected release candidate was executed in positive mode with ModifiedCosine, a 0.02-Da fragment tolerance, cosine ≥ 0.70, six matched peaks, reciprocal Top-K = 10, maximum component size 100, local top-six filtering within ±50 Da, precursor exclusion ±17 Da, minimum sample/blank ratio 5 and analytical RT gap 0.60 min. Independent molecular reconstruction, quality-guided representative selection and default spectral cleaning were enabled; no automatic contaminant quarantine or quality exclusion was requested. The run log, input checksums, scoring manifest and exported graphs are retained.

The archived GNPS-FBMN and GNPS-IIMN outputs were compared on the same feature identifiers as CASCADE. Selected fragmentation signatures were screened retrospectively in the original MGF using identical criteria for the three graphs (separate mass-tolerance screens at 0.02 Da and 20 ppm; minimum 1% relative intensity). The graph comparison and chemical-signature screening procedures are documented in Additional file 1: Supplementary Methods S5 and S6.

The Build-stage motif and chemical-cohesion audits were enabled. Exploratory downstream library searching, MetFrag-derived candidate review and propagation were also run on the fixed graph; their settings and descriptive outputs are provided separately (Additional file 1: Supplementary Methods S4 and Supplementary Results). They are not included in the comparative assessment of annotation performance.

## Results and Discussion

All comparisons use the same CCS-corrected CASCADE v2.0.6 Build. Native GNPS graphs preserve their original context, whereas induced graphs on identical feature IDs are used for quantitative comparisons. This distinction is essential because feature-level and representative-level networks describe different analytical populations [1, 10, 11].

### Analytical data qualification: a prerequisite for molecular networking

Analytical feature qualification was performed prior to spectral similarity assessment and molecular network construction. Chromatographic peak definition, precursor purity, background ions and sample-to-blank behavior determine whether a feature is an appropriate object for spectral comparison [6, 7, 8, 9]. On the 1,196 aligned MZmine features, CASCADE excluded 55 according to the sample-to-blank criterion (4.6%). All 55 were retained in the archived GNPS-FBMN graph, and 19 had at least one non-self spectral connection. Thus, approximately one-third of the blank-associated features were not simply isolated signals but actively contributed to the connectivity of the spectral network. Their presence may influence the organization and subsequent chemical interpretation of molecular families, particularly when background ions share fragmentation patterns with sample-derived compounds. This is a direct example of how the analytical input affects network interpretation which can accept prefiltered feature tables [9, 11]. Of the 1,141 features retained after blank screening, five lacked an MGF spectrum, leaving 1,136 represented source ions (Fig. 2A; Additional file 1: Fig. S1).

**Figure 2.**
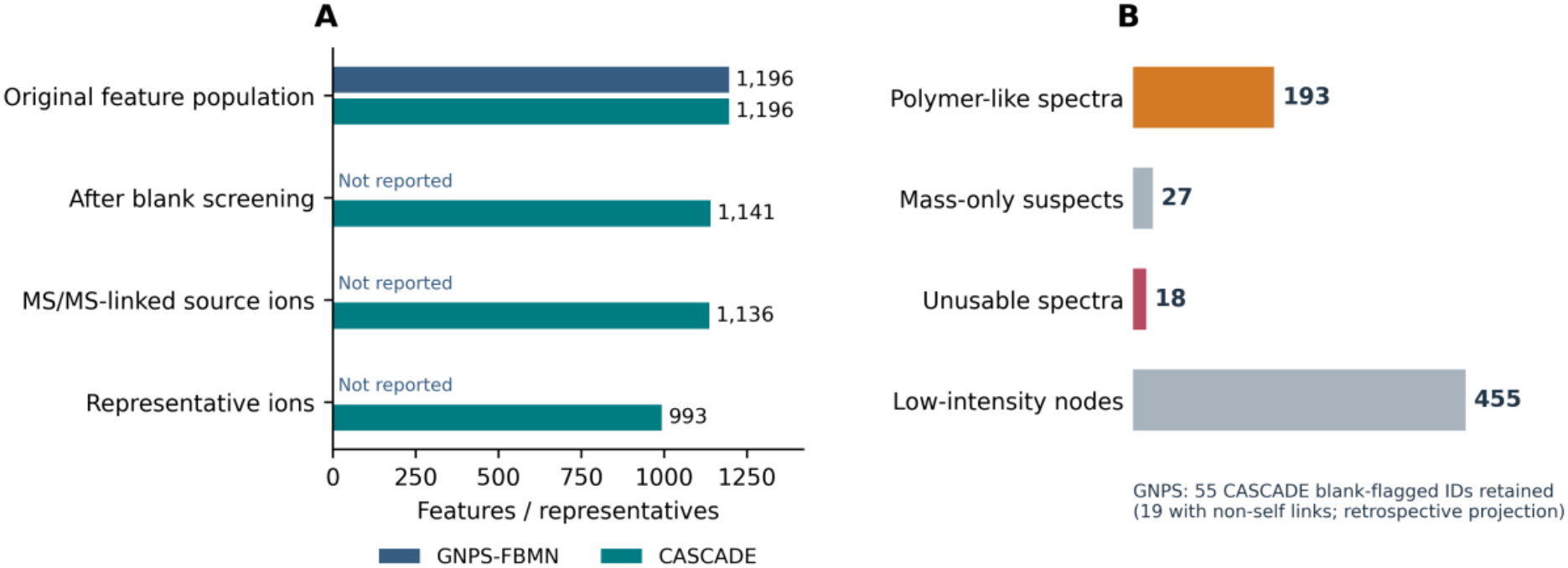
Analytical qualification and ion identity resolution of the porcine liver dataset. (A) Comparison of feature counts between GNPS-FBMN and CASCADE across successive analytical qualification steps, including blank screening, selection of MS/MS-linked source ions, and ion identity resolution. Intermediate feature counts were not available in the original GNPS-FBMN archive. (B) Distribution of CASCADE analytical audit flags, including polymer-like spectra, mass-only suspects, unusable spectra, and low-intensity nodes. These categories are not mutually exclusive and do not represent cumulative feature exclusions. Retrospective inspection of the original GNPS-FBMN network revealed that all 55 blank-associated features excluded by CASCADE were retained, of which 19 were connected to at least one other node.

The cleaning audit flagged 193 polymer-like spectra, 27 precursor-mass background candidates, 18 unusable representative spectra and 455 low-intensity representatives. These categories overlap and have different denominators. In particular, 11 of the 27 Keller mass candidates met the blank-exclusion criterion; the inventory contains 14 PEG, six PPG, two polysiloxane and one each of oleamide, BHA, TPO, reduced Triton and acetonitrile candidates (Additional file 1: Table S3). The distinction between a blank-associated exclusion and a tentative mass match is analytically consequential: a repeat mass or a database coincidence can guide investigation of laboratory background but cannot establish its origin [8, 29]. This distinction is particularly important for homologous series such as PEG and PPG, whose repetitive fragmentation patterns can generate extensive and highly connected spectral communities. A high spectral similarity within such a community may reflect the repetitive chemistry of polymeric background ions instead of biologically relevant molecular diversity. Conversely, systematic removal of all features exhibiting polymer-like fragmentation or matching a reported contaminant mass could result in the exclusion of relevant sample-derived compounds. The recorded run applied routine spectral peak filtering, but no contaminant-specific product-ion deletion was triggered. CASCADE preserves the evidence for reviewing this distinction.

Before network construction, analytical qualification separates features that meet the exclusion criteria from those flagged for further investigation. The corresponding records remain available during network investigation. Ion identity reconstruction subsequently addresses whether retained features may represent different ionic forms of the same compound.

### From ionic features to molecular entities: what does a node represent?

Electrospray ionization generates multiple signals from a single neutral compound, including adducts, isotopologues and in-source fragments. Treating each ion as a distinct metabolite can inflate apparent chemical diversity and alter network connectivity. GNPS-IIMN and related grouping strategies address this issue [1, 13, 14]. CASCADE independently reconstructs candidate ion identities from mass differences, retention times (RTs), abundance correlations and, where comparable, ion-mobility evidence. The 1,136 represented source ions were consolidated into 993 representatives, comprising 894 single-ion and 99 multi-ion groups. The reduction of 143 source-ion entries (12.6%) therefore reflects a change in the analytical unit of representation.

The GNPS-IIMN group 76 illustrates the relevance of ion mobility to this reconstruction (Fig. 3A, B). GNPS groups six ions, whereas CASCADE retains two representatives, 37540 and 37609, with almost identical mean neutral masses (465.309 and 465.309 Da). Their protonated ions differ by only 0.13 ppm in calibrated m/z and 0.002377 min in RT and exhibit strongly correlated MS1 abundances (r = 0.970 across 85 biological injections). Nevertheless, their experimental CCS values are 203.01 and 212.26 Å², a relative difference of 4.45%. The corresponding dehydrated ions exhibit a similar separation (203.24 and 212.48 Å²). These observations support retaining distinct mobility-resolved ion populations, although they do not establish whether the underlying species are molecular isomers or gas-phase conformers. This distinction is particularly important because CCS differences between different adducts cannot be interpreted in the same way [20, 21, 22]. Further examples of concordant and alternative ion assignments, together with the underlying MS1 correlations, are provided in Additional file 1: Table S1.

**Figure 3.**
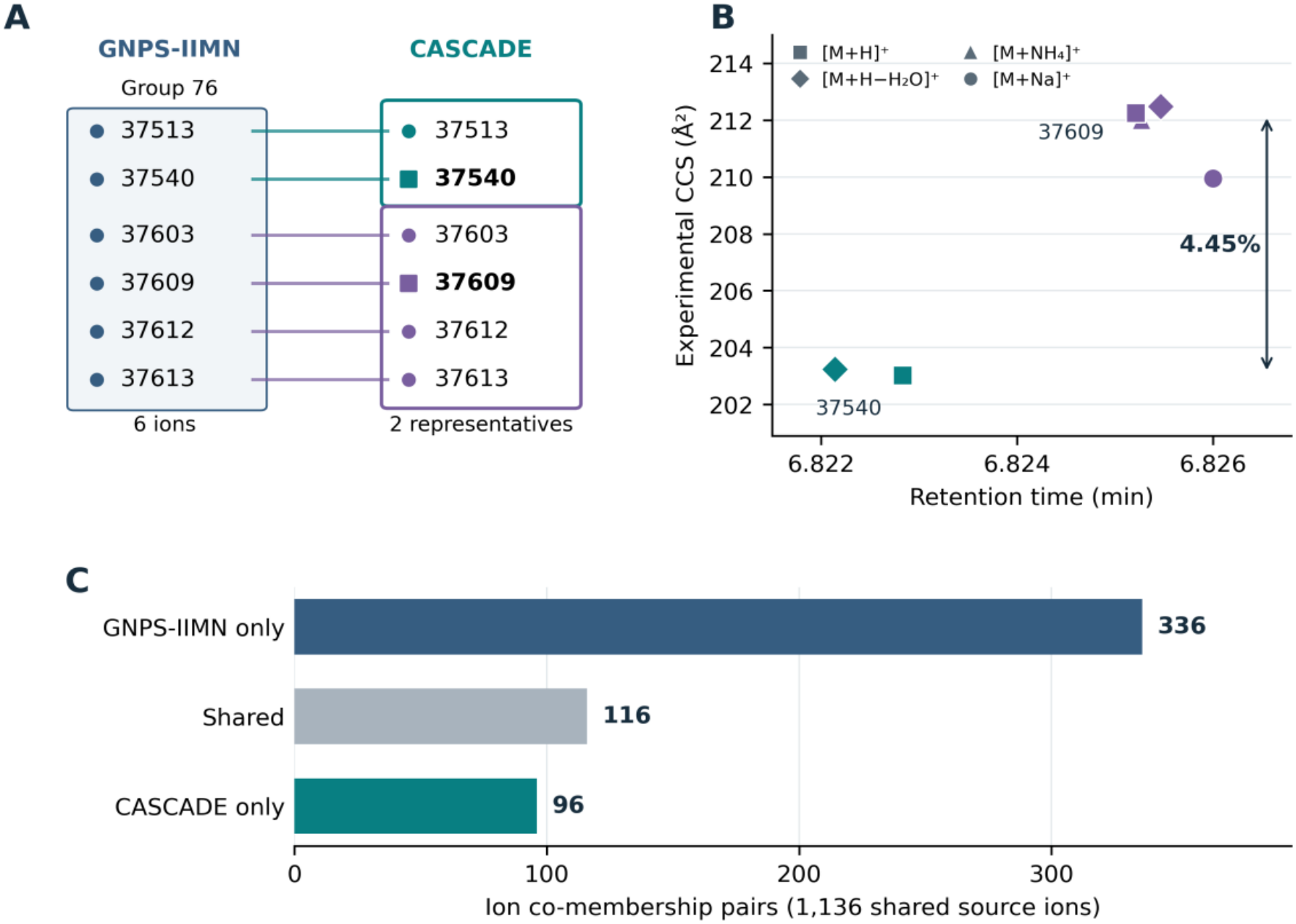
Experimental evidence supporting ion identity reconstruction in CASCADE. (A) Comparison of GNPS-IIMN group 76, comprising six source ions, with the two distinct ion groups reconstructed by CASCADE. Connecting lines indicate identical source-feature identifiers and squares denote the selected representative ions. (B) Experimental retention time (RT) and collision cross section (CCS) values of the six ions. Symbols distinguish ion forms, while colours identify the two CASCADE ion groups. The arrow indicates the relative CCS difference (4.45%) between the two protonated ions, illustrating the contribution of ion mobility measurements to ion identity resolution. (C) Comparison of ion co-membership pairs identified by GNPS-IIMN and CASCADE across the same population of 1,136 source ions, distinguishing shared and method-specific ion associations.

Across the same 1,136 source identifiers, GNPS-IIMN and CASCADE share 116 ion co-membership pairs, with 336 specific to GNPS-IIMN and 96 to CASCADE (Jaccard index, 0.212; Fig. 3C). Native node counts alone (986 for GNPS-IIMN and 993 for CASCADE) are not directly comparable because the eligible ion populations differ. The observed agreement and disagreement illustrate that CASCADE does not simply seek to maximize ion condensation. Instead it reconstructs candidate molecular entities while preserving the original ion-level evidence and retaining analytically distinct populations. This distinction provides the basis for investigating how spectral relationships between the selected representatives are subsequently organized into molecular networks.

### Beyond spectral similarity: analytical reconstruction of molecular networks

High spectral similarity alone is not sufficient to define a chemically interpretable network. A connected component can unite otherwise distinct spectral regions through a small number of bridging edges, even when distant members share little chemical evidence. CASCADE therefore separates the existence of a spectral match from its role in the primary network. The spectral search produced 1,557 relationships before the component-size safeguard removed 190 edges. Of the 1,367 supernetwork edges, 1,142 (83.5%) remain in the primary graph; the 225 separated links remain inspectable. Non-singleton components increase from 73 to 81 and singletons from 417 to 468 (Table 1). Of the retained primary links, 375 are recorded as potentially admissible for downstream hypothesis transfer. The three evidence levels-spectral association, analytical partition and permission to transfer an annotation-are not interchangeable.

**Table 1.** Graph-level summary statistics for CASCADE and archived GNPS networks. The original GNPS-FBMN and condensed GNPS-IIMN networks are reported in their native graph contexts. Direct comparison between GNPS-FBMN and CASCADE is performed on an identical population of 993 representative feature IDs. Non-singleton components correspond to connected components containing at least two nodes, whereas singletons are isolated nodes.

| **Network** | **Nodes** | **Edges** | **Non-singleton components** | **Singletons** |
|---|---|---|---|---|
| GNPS-FBMN (original) | 1,196 | 1,343 | 98 | 542 |
| GNPS-IIMN (condensed) | 986 | 1,202 | 78 | 415 |
| GNPS-FBMN (matched IDs) | 993 | 1,086 | 85 | 454 |
| CASCADE spectral supernetwork | 993 | 1,367 | 73 | 417 |
| CASCADE primary network | 993 | 1,142 | 81 | 468 |

The complete native GNPS-FBMN graph (1,196 features, 1,343 edges) and the CASCADE primary graph (993 representatives, 1,142 edges) provide the overall analytical context (Additional file 1: Fig. S1). On the same 993 representative IDs, GNPS contains 1,086 edges and CASCADE 1,142: 672 shared, 414 specific to GNPS and 470 specific to CASCADE (Jaccard index 0.432). Forty-one of the 85 non-singleton GNPS components intersect multiple CASCADE components; conversely, 38 of the 81 CASCADE components span multiple GNPS components. Sixty-six representatives isolated in the induced GNPS graph gain a connection in CASCADE, including 62 original FBMN singletons, whereas 80 connected GNPS representatives become isolated (Fig. 4). GNPS-FBMN shares 801 edges with the spectral supernetwork (Jaccard index 0.485), of which 129 are set aside by analytical partitioning. Of the 225 separated edges, 129 occur in GNPS and 96 are specific to the supernetwork; thus, 285 of the 414 GNPS-specific edges in the primary comparison were already absent before partitioning. These observations establish that CASCADE neither simply prunes edges nor maximizes connectivity. Differences in spectral preprocessing, candidate search and neighborhood selection also contribute to the observed reorganization [10, 11, 17].

**Figure 4.**
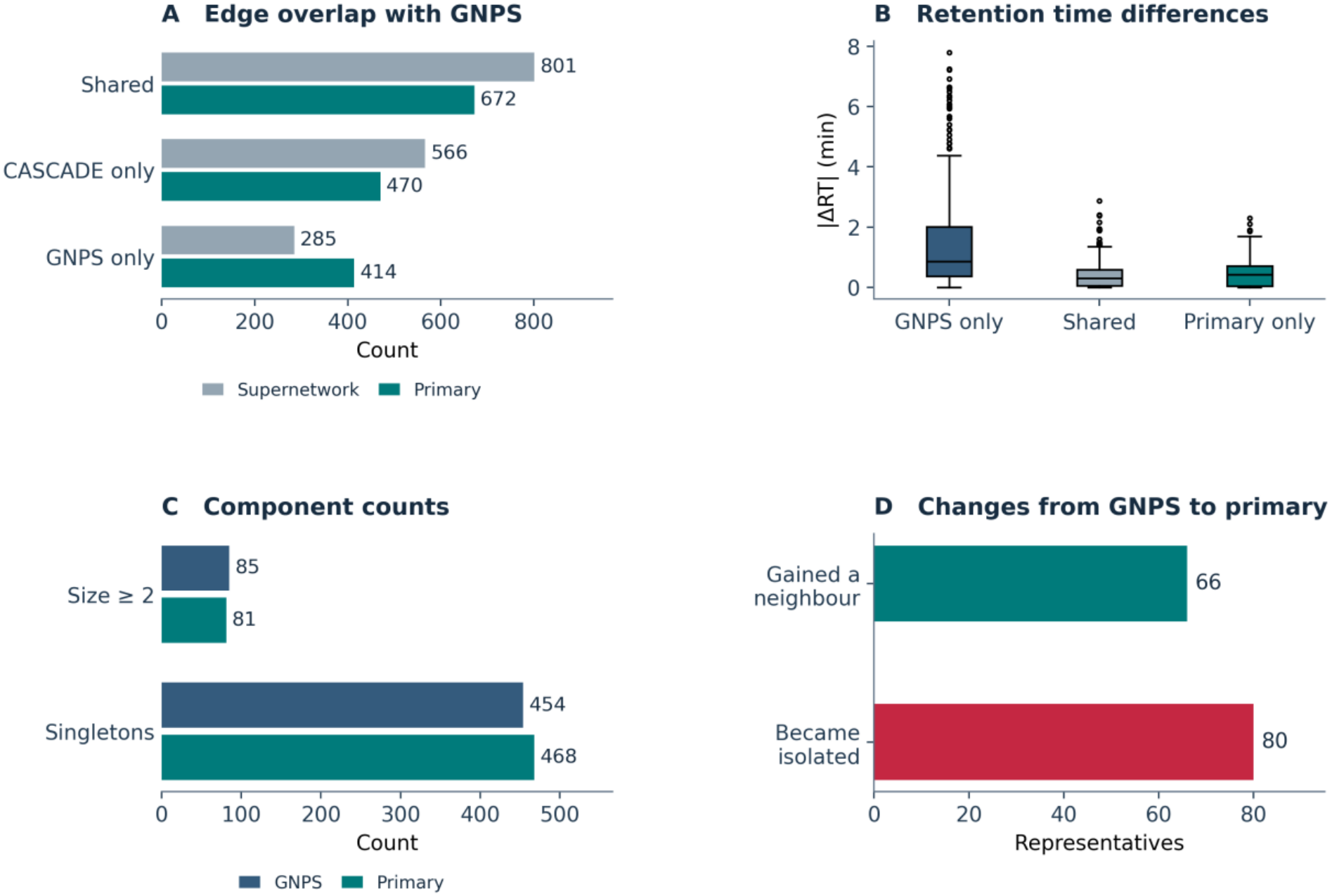
Comparative analysis of GNPS-FBMN and CASCADE network topology on an identical population of 993 representative feature IDs. (A) Distribution of shared and workflow-specific edges between GNPS-FBMN and both CASCADE graph layers (spectral supernetwork and primary network). (B) Distribution of absolute retention time differences (|ΔRT|) between connected nodes for each edge category in the primary-network comparison. Boxplots represent the median and interquartile range (IQR), with whiskers extending to 1.5 times the IQR and individual points indicating outliers. (C) Comparison of the numbers of non-singleton connected components and singletons. (D) Changes in node connectivity between GNPS-FBMN and CASCADE, distinguishing previously isolated nodes that gained connectivity from previously connected nodes that became isolated.

Despite the modest increase in total edge count (5.2%), only 43.2% of the union of edges is shared. The main difference is therefore the organization of the relationships, not their number. Chemical-signature analysis is therefore needed to interpret the reorganised relationships.

A 43-representative spectral region containing feature 40618 illustrates the analytical basis of partitioning. The complete GNPS context contains 59 features and 155 edges; on the 43 matched IDs, GNPS contains 109 edges in seven components. The CASCADE supernetwork has 142 edges and the primary graph retains 95 in 11 regions (Additional file 1: Supplementary Results, analytical partitioning). Separated links retain high modified-cosine scores (median 0.9064, versus 0.9346 for retained links) but span larger RT differences (1.774 versus 0.583 min). Since chromatographic discontinuities contribute to partitioning, this contrast is expected; it does not demonstrate that the separated spectral matches are incorrect. Preserving them in the supernetwork is particularly useful when a shared headgroup or a homologous series connects molecules with different retention behavior. Whether the resulting regions carry chemically interpretable signatures is examined below.

### Chemical characterization of representative molecular families

The chemical consequences of reconstruction were investigated using spectral regions with different fragmentation behavior. Polyether-like patterns illustrate repetitive fragmentation and potential analytical background, whereas candidate bile-acid and lipid families illustrate the recovery or separation of relationships sharing selected fragmentation signatures. Native GNPS components are retained for visualization; marker counts are compared on identical representative IDs using the original MGF, without relying on the displayed family labels. The markers are selected indicators of possible shared chemistry, not exhaustive or exclusive class identifiers (Additional file 1: Supplementary Methods S6). The objective is to examine the chemical information carried by the reconstructed relationships.

### Polyether-like signatures: homologous patterns and analytical background

Polyethers provide an instructive case because repeat units with compositions C₂H₄O (44.026 Da) and C₃H₆O (58.042 Da) can generate recurring mass spacings and product-ion series [8, 29, 31, 32]. The individual product ions are not unique to PEG or PPG: related polyethers, functionalized derivatives and copolymers may share them, and fragmentation depends on ion form and activation conditions. One polyether-like CASCADE region contains 94 representatives and 315 primary edges. Its complete GNPS context contains 134 features and 302 edges; on the same 94 IDs, GNPS contains 205 edges in 22 components, compared with one connected CASCADE region (Additional file 1: Fig. S2). The rule-based audit provisionally labels 64 representatives PEG-like, 18 PPG-like, 11 mixed and one unresolved. The observed frequencies of selected rule-matched product ions are shown in Additional file 1: Fig. S2C; these ions illustrate possible repeat-unit chemistry. Re-screening the original MGF at 20 ppm yields 86 spectra containing both selected PEG-like ions (m/z 89.059 and 133.086) and 44 containing both selected PPG-like ions (m/z 117.091 and 175.133). By these counts, at least 36 of the 94 spectra carry both signatures, illustrating their nonexclusive nature. Differences from the archived rule counts reflect the distinct screening criteria.

Within the 94-representative region, edges connecting spectra containing both selected PEG-like ions increase from 179 to 275 (+53.6%), while their proportion remains 87.3% in both graphs. Thus, the increase concerns coverage of this spectral pattern, not greater specificity for PEG. Edges sharing the selected PPG-like pair increase from 77 to 138 (37.6% to 43.8%). In a second polyether-like region of 40 representatives, the corresponding counts increase from 51 to 110 and from 42 to 88, among 55 GNPS and 123 CASCADE edges. All 14 recovered original GNPS singletons across the two regions contain both selected PEG-like ions at 20 ppm. Precursor m/z differences compatible with integer repeat units provide complementary, although not definitive, evidence: the counts for 44.02621-Da multiples increase from 89 to 96 in the larger region and from 19 to 34 in the smaller region; for 58.04186-Da multiples, they increase from 34 to 36 and remain four, respectively. These observations identify groups of signals suitable for joint investigation of potential homologous series and analytical background, without establishing adduct-resolved homologues or the origin of the signals.

The larger polyether-like component is not treated as a single annotation domain. Nineteen links between different provisional subtype categories are flagged for transfer review (Fig. 5). This distinction allows the analyst to retain a spectral relationship without automatically extending a PEG-like or PPG-like assignment across it. Together with blank ratios and the background mass inventory (Analytical data qualification), these observations provide a practical basis for investigating possible polymer-related interferences without equating a shared fragmentation pattern with a confirmed contaminant.

**Figure 5.**
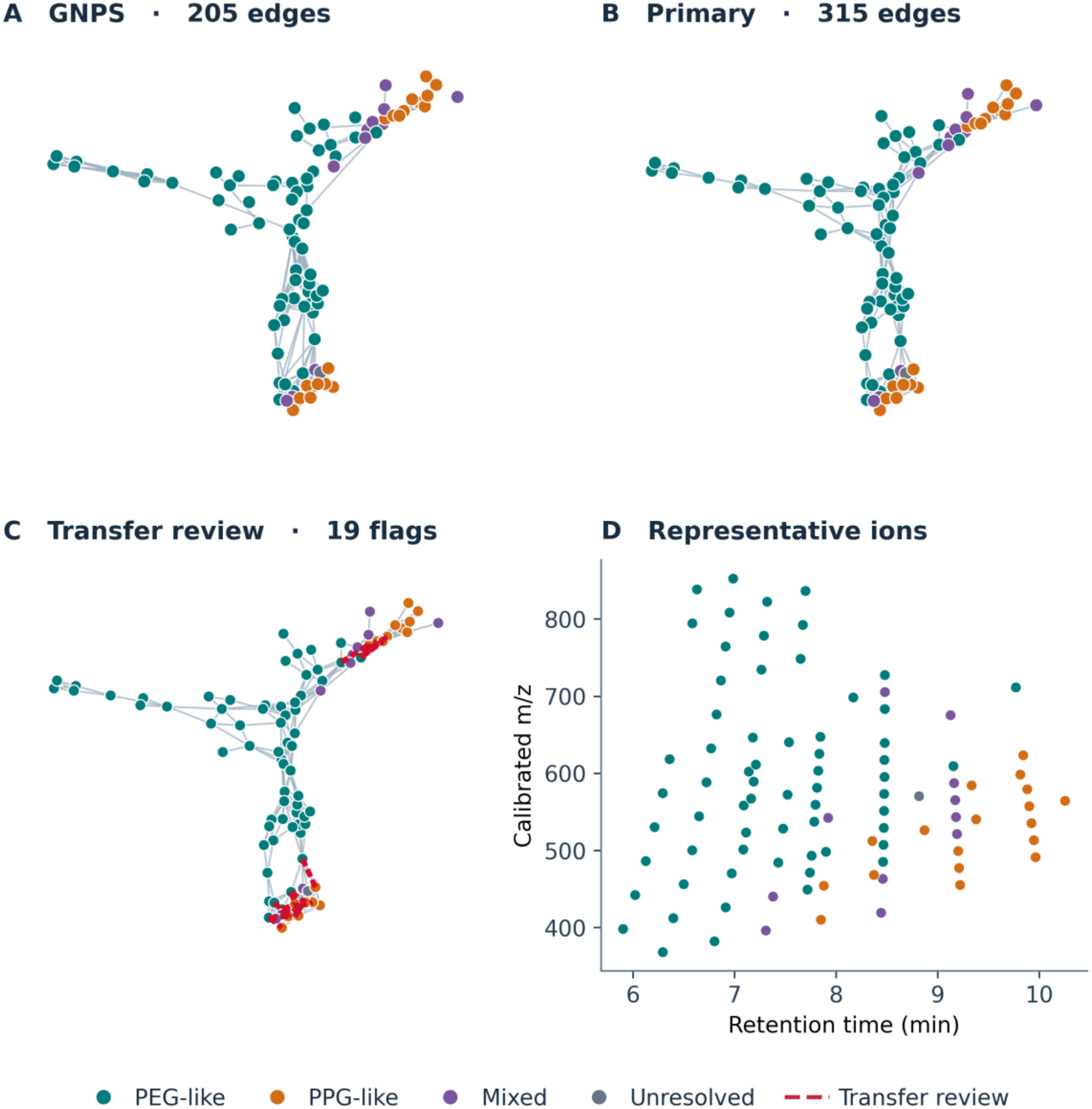
Cross-series review of the polyether-like region identified by CASCADE. (A) GNPS-FBMN induced subgraph corresponding to the polyether-like region. (B) Corresponding CASCADE primary-network subgraph comprising the same 94 representative ions. (C) CASCADE cross-series transfer review for the same region. (D) Retention time versus calibrated representative m/z for the same ions. Node positions were kept fixed across panels A-C to facilitate direct visual comparison. Node colours indicate provisional CASCADE rule-based categories and are projected onto the GNPS-FBMN graph for comparison; they do not represent GNPS annotations. Dashed red edges in panel C indicate review flags. The polymeric identity and background origin of these features remain unconfirmed.

### Bile acids: recovery of relationships in a cholane-like region

Bile acids provide a biological counterpart to the polyether series. Variations in hydroxylation and glycine or taurine conjugation can alter precursor masses and fragmentation while preserving the steroidal framework [21, 33, 34]. The selected cholane-like region comprises 15 representatives from 20 source ions and 46 CASCADE edges. Its complete GNPS context contains 30 features and 97 edges; on identical representative IDs, GNPS contains 24 edges in two components, whereas CASCADE connects all 15 in one component (Additional file 1: Fig. S3). Eight representatives carry cholane-like rules, six are unresolved and one has a competing acylcarnitine-like proposal. The paired m/z 337.2526/355.2632 signature is present in nine representatives at both tested tolerances. The 18.0106-Da difference is compatible with water loss, as expected for hydroxylated steroidal structures, but is not itself specific to bile acids. Pair-positive edges increase from eight to 16, including nine CASCADE-specific and one GNPS-specific relation. This gain concerns a subset of spectrally supported relationships.

The recovered GNPS singleton 42501 (Additional file 1: Table S2) illustrates how the new connections can be used to interrogate a molecular structure. It has two neighbours in the primary graph, 42479 and 41024, with modified cosines of 0.7031 and 0.7039, respectively, both close to the 0.70 threshold. Its calibrated precursor m/z is 373.273132, compared with 430.295 for neighbor 42479 (Δm/z 57.0216 Da; ΔRT 0.0065 min). The modified cosine of 0.7031 is supported by six direct and two precursor-shifted matches (Fig. 6). Direct pairs include m/z 93.069216/93.069128, 105.068948/105.069055 and 319.239127/319.239037 (42479/42501). A prominent shifted pair, 412.280282/355.258667, differs by 57.021615 Da, essentially the precursor spacing, and is consistent with a water loss from both precursors. This shifted pair accounts for 41.5% of the summed intensity products in the cosine numerator; the product ion at m/z 355.258667 contributes 55.4% of the numerator for the link to 41024. A second shifted pair occurs at 413.283730/356.262003. The precursor difference is compositionally compatible with C₂H₃NO (57.02146 Da), the net mass of glycine conjugation, providing a hypothesis to examine; it assumes comparable ion forms. The low-mass shared fragments alone are not steroid-specific, and neither precursor has an independently assigned ion form. Taken together with the cholane-like signature in 42501, the observed pairs justify examining a shared steroidal context and possible conjugation-related differences [21, 33–34]. The recovered spectral connections provide additional experimental evidence for investigating the structural characteristics of feature 42501.

**Figure 6.**
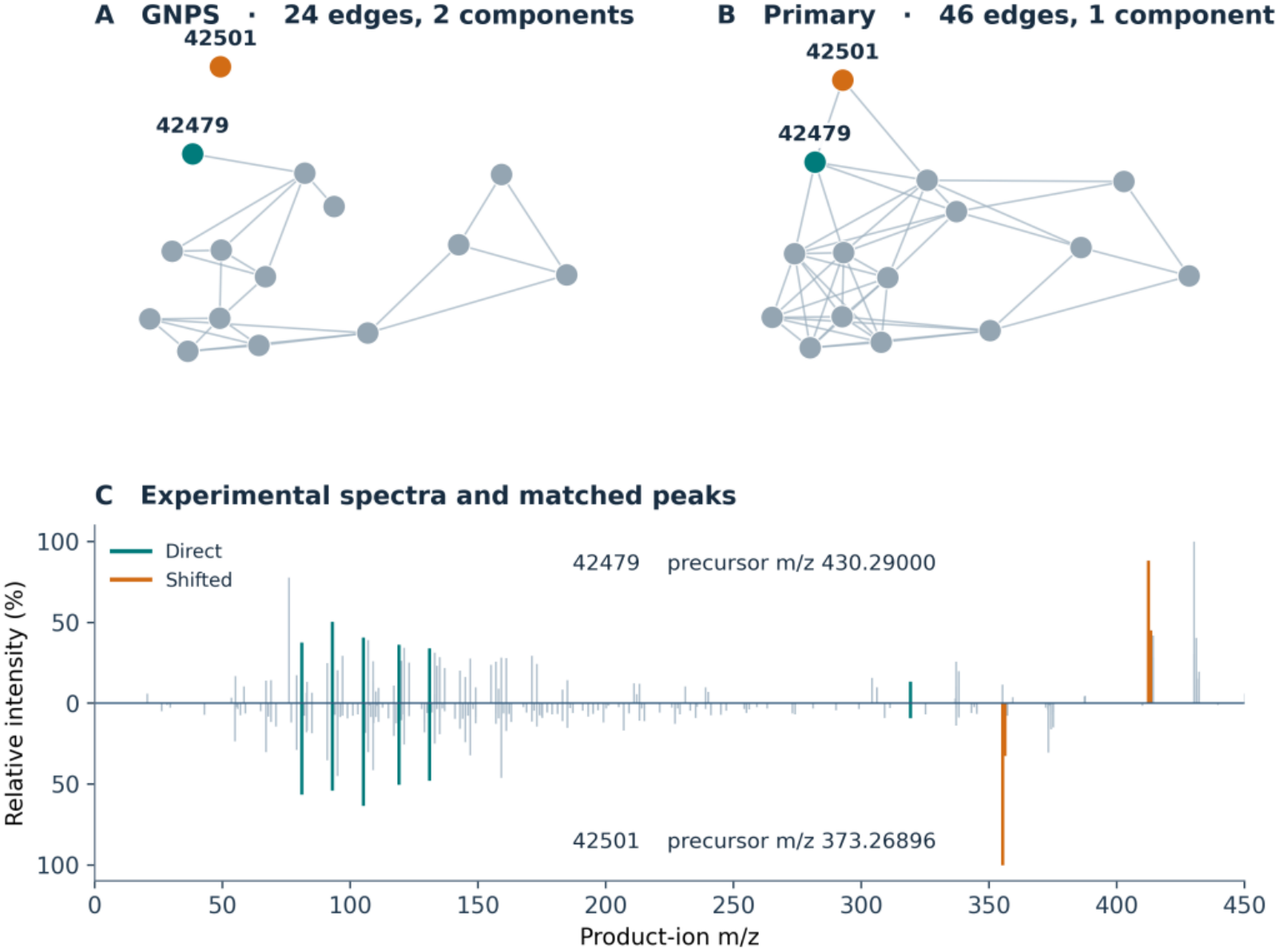
Recovery of connectivity for the original GNPS-FBMN singleton 42501 by CASCADE. (A) GNPS-FBMN induced subgraph and (B) CASCADE primary-network subgraph constructed from the same 15 representative feature IDs, comprising 24 and 46 edges, respectively. Node positions were kept fixed across both panels to facilitate direct topological comparison. (C) Mirror plot of the experimental MS/MS spectra of features 42479 and 42501 extracted from the original MGF file. Direct product-ion matches (teal) and precursor-mass-shifted matches (orange) recorded by CASCADE are highlighted on the experimental spectra. Intensities were independently normalized to the base peak of each spectrum. Spectral similarity calculations for network construction were performed using filtered and mass-calibrated spectra, whereas the displayed precursor m/z values correspond to those reported in the original MGF file. The absence of an edge in GNPS-FBMN does not necessarily imply a cosine similarity score of zero.

### Lipid-class networks: headgroup signatures and chromatographic separation

In a PE/LPE-like region of 20 representatives, 19 carry both selected markers at 20 ppm. Pair-positive connectivity increases from 54/54 to 76/78 edges, while the corresponding fraction changes from 100% to 97.4%. This supports broader coverage of ethanolamine-related fragmentation [35, 36] (Additional file 1: Fig. S4A-C).

Two phosphocholine-rich regions similarly show local increases in pair-positive edges (52 to 54 and 37 to 45). Phosphocholine markers are shared by PC, LPC and SM and do not distinguish individual lipid classes or species [35, 36] (Additional file 1: Fig. S4D-F).

For an eight-representative acylcarnitine-like region containing feature 45826, pair-positive edges increase from 13 to 21, but all 12 additional GNPS features also carry the marker pair [34, 37] (Additional file 1: Fig. S5A, B). By contrast, the group containing feature 9968 decreases from 24 to 21 positive edges. Both groups belonged to the same native GNPS component of 20 features. This local gain does not imply complete recovery of the candidate family.

### Additional metabolic signatures: purines and glutathione

The additional purine-like and glutathione-candidate screens illustrate the limits of local network enrichment. Purine-positive edges increase locally from three to six but decrease globally from 23 to 22 (Additional file 1: Fig. S5C-F and Supplementary Results).

### Global evaluation of chemical network reconstruction

Acylcarnitine-like signatures illustrate the complementary roles of the spectral supernetwork and the analytically reconstructed primary graph. Although the number of edges connecting spectra bearing both selected markers decreased from 70 in the supernetwork to 48 in the primary graph, all 52 marker-positive representatives were preserved. The largest marker-positive spectral component, comprising 23 representatives, was reorganized into three connected groups of eight, eight and six representatives, together with one isolated representative.

Interestingly, one of these groups contained higher precursor masses (*m/z* 370-452) and longer retention times (8.72-10.82 min), whereas the other two groups contained lower precursor masses and shorter retention times. Despite similarly high modified-cosine scores, separated relationships exhibited substantially larger precursor mass and retention-time differences than retained relationships. This organization is consistent with the chromatographic behavior expected for acylcarnitines bearing different acyl chains [34, 37], although further structural evidence is required to establish their individual compositions.

The separated spectral relationships remain available in the supernetwork, whereas the primary network retains analytically coherent subgroups. Broad fragmentation relationships remain accessible in the supernetwork, while the primary graph facilitates the investigation of more localized analytical populations and potential chemical subfamilies.

The global marker audit (Fig. 7; Table 2) and the two CASCADE graph layers help explain these changes. Before partitioning, the supernetwork contains 418 PEG, 244 PPG, 24 cholane-like, 77 PE/LPE, 129 phosphocholine and 70 acylcarnitine pair-positive edges. Primary reconstruction preserves 97.4%, 94.7%, 66.7%, 100%, 84.5% and 68.6%, respectively. All 77 links bearing the selected PE/LPE-like signature survive, although 223 edges evaluable for this signature are separated. For the PEG-like and PPG-like signatures, most of the additional marker-positive relationships arise in the spectral search and survive the analytical partition. By contrast, the reduction in global acylcarnitine connectivity is associated with separation of 22 of 70 supernetwork-positive edges. All 22 cross recorded analytical-subnetwork boundaries; none meets the comparable-ion mobility criterion. Their median |ΔRT| is 5.949 min, compared with 0.627 min for retained edges, despite similarly high modified-cosine scores (0.9756 versus 0.9821). Because RT discontinuities are used for partitioning, this RT contrast describes the separation and does not independently validate the groups. The corresponding median absolute precursor m/z differences are 154.172 and 15.023 Da, respectively. For example, separated features 9968 and 52639 are linked in GNPS and in the CASCADE supernetwork (modified cosine 0.9875); these features (m/z 232.154 and 400.342; RT 3.60 and 10.248 min) differ by 168.188 Da, close to twelve CH₂ units (168.188 Da). Assuming protonated intact acylcarnitines, these masses are compatible with C4 and C16 saturated acyl chains. The assumption remains provisional because their ion forms are unassigned. Nevertheless, the observations are consistent with the established dependence of acylcarnitine retention on chain length and unsaturation [34, 37]. The analytical partition can consequently separate candidate long-range homologous relationships despite a shared carnitine-like fragmentation pattern. The supernetwork preserves these broader candidate chemical relationships, while the primary graph supports more localized investigation.

**Figure 7.**
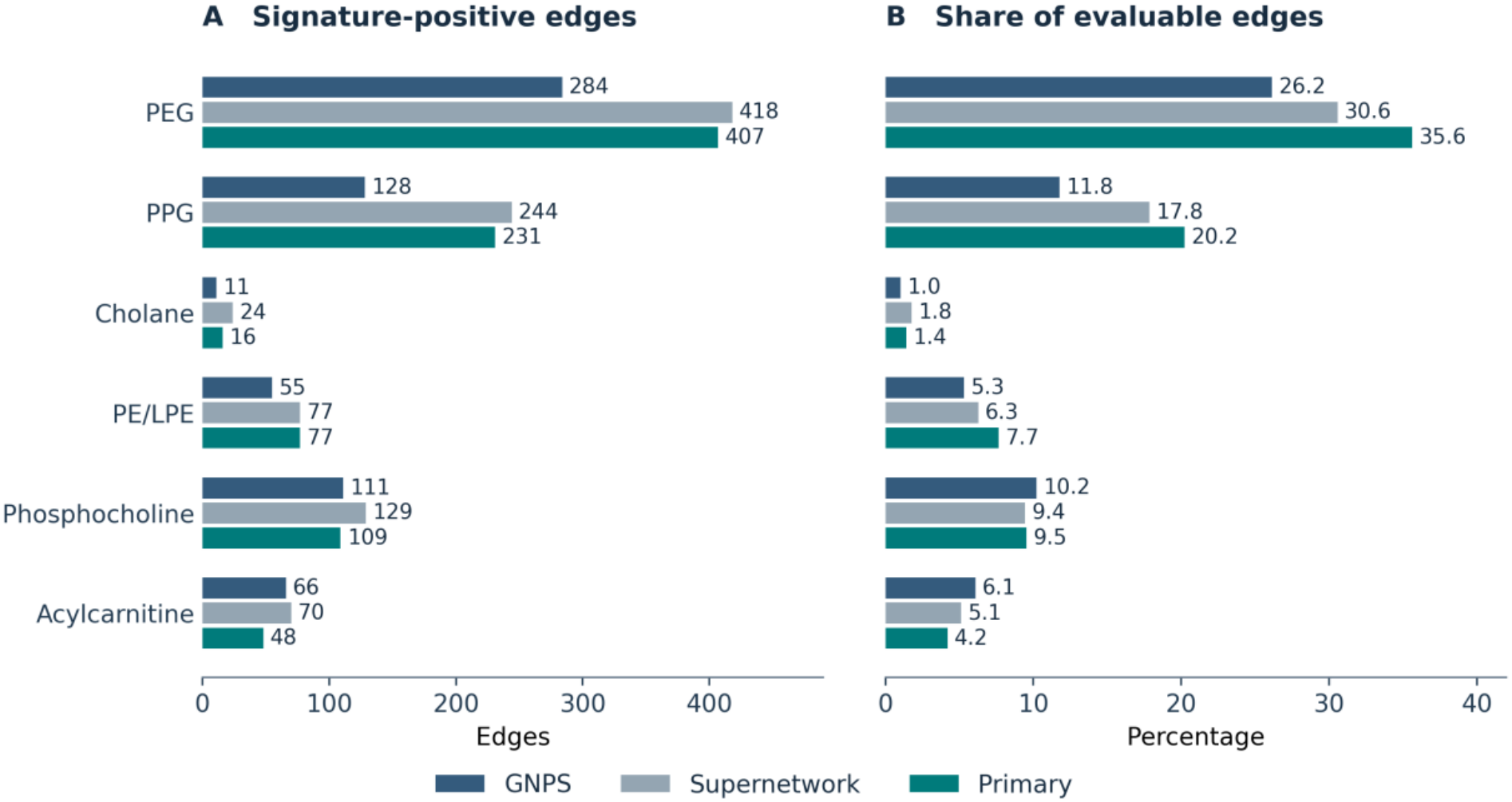
Fragmentation signature-based connectivity across the 993 matched representative ions. (A) Number of signature-positive edges in GNPS-FBMN, the CASCADE spectral supernetwork, and the CASCADE primary network, determined by retrospective screening of the original MS/MS spectra using a mass tolerance of 20 ppm. (B) Proportion of signature-positive edges relative to the total number of evaluable edges in each network. An edge was considered signature-positive when both connected nodes exhibited both selected fragmentation markers at intensities of at least 1% of their respective spectral base peak. For PE/LPE, the evaluation was restricted to spectra with explicitly assigned singly charged precursor ions (890 representatives). No edge was positive for the putative phthalate signature at this mass tolerance (0 in each graph); it is therefore not shown. Chemical family labels refer to selected, nonexclusive fragmentation signatures and should not be interpreted as confirmed chemical-class assignments.

**Table 2.** Connectivity of selected nonexclusive fragmentation signatures and edge retention following analytical reconstruction in CASCADE. Signature-positive edges were identified by retrospective screening of the original MS/MS spectra using a mass tolerance of 20 ppm across the same population of 993 representative feature IDs. Edge retention is expressed as the percentage of signature-positive edges in the CASCADE spectral supernetwork preserved in the primary network. Relative changes in connectivity are calculated with respect to GNPS-FBMN. Fragmentation signatures are not mutually exclusive and do not establish definitive chemical-class or structural identities. Edge retention = 100 × (primary network / spectral supernetwork). Relative change = 100 × (primary network − GNPS-FBMN) / GNPS-FBMN. For PE/LPE, only spectra with explicitly assigned singly charged precursors were considered (890 representatives).

| **Fragmentation signature** | **GNPS-FBMN positive edges** | **Supernetwork positive edges** | **Primary network positive edges** | **Edge retention (%)** | **Relative change vs GNPS-FBMN (%)** |
|---|---|---|---|---|---|
| PEG-like | 284 | 418 | 407 | 97.4 | +43.3% |
| PPG-like | 128 | 244 | 231 | 94.7 | +80.5% |
| Cholane-like | 11 | 24 | 16 | 66.7 | +45.5% |
| PE/LPE-like | 55 | 77 | 77 | 100.0 | +40.0% |
| Phosphocholine-related | 111 | 129 | 109 | 84.5 | -1.8% |
| Acylcarnitine-like | 66 | 70 | 48 | 68.6 | -27.3% |

### Exploring molecular networks: complementary analytical and annotation tools

The chemical examples above illustrate why a reconstructed network should remain an investigational object instead of a static visualization. By retaining source-ion membership, measured MS/MS spectra, matched product ions, neutral losses and chromatographic and mobility descriptors, CASCADE allows users to trace a relationship back to its analytical evidence and to examine competing interpretations. For larger components, the integrated Leiden algorithm [30] provides a complementary view of internal communities without changing the primary graph. Unlike the analytical partition used during Build, this optional subdivision is based on graph topology. It can guide investigation of potential subfamilies, while systematic comparison of community-specific fragments and neutral losses remains a direction for future development.

The same environment supports experimental library matching and candidate-structure investigation using the MetFrag-derived Python implementation [26], available through the ARGOS interface. Candidate fragments can be examined alongside experimental spectra and the network context; controlled hypothesis transfer and optional AI-assisted review provide additional ways to interrogate the retained evidence. These tools extend the practical utility of CASCADE from network construction to chemical investigation. Exploratory downstream outputs are documented in Additional file 1 (Supplementary Results), but the present study does not benchmark annotation algorithms or evaluate Leiden partitions. The contribution examined here is the analytical reconstruction and chemical characterization of the networks on which these tools operate.

### Limitations and future directions

The case studies and matched-representative comparison demonstrate that analytical reconstruction changes the organization of chemical signatures. The interpretation of the resulting networks nevertheless depends on the quality and specificity of the underlying analytical measurements and fragment markers. The retrospective signatures were selected from rules and case studies and screened on spectra that also contributed to graph construction; they do not constitute an independent structural truth set. Even accurate product-ion masses and repeat-unit spacings may be shared by different chemical structures. Accordingly, the reported edge counts measure connectivity of selected fragmentation patterns, not class-assignment sensitivity or specificity. A background mass match does not establish contaminant origin, as illustrated by the putative phthalate pair, for which 23 primary edges satisfy the 0.02 Da criterion and none satisfies the 20-ppm criterion (Additional file 1: Table S4 and Supplementary Results).

The experimental contribution of mobility is evident at the ion-grouping stage (the ion-identity reconstruction analysis). However, despite CCS availability for 989/993 representatives, no primary edge meets the comparable-ion criterion; one potential conflict is recorded in the supernetwork (43593-43632, 4.667% relative CCS difference). Its effect on global edge topology is consequently not established in this dataset. Moreover, the comparison with archived GNPS describes complete workflows with different spectral processing and candidate selection. Evaluation on identical prequalified inputs, independently characterized reference compounds and additional datasets would help establish the individual contributions and transferability of reconstruction. Recent polarity-independent neutral molecular networking illustrates another direction for integrating ionization modes [38]. The present evaluation is restricted to positive-ion data. Independent targeted verification of network-derived hypotheses could build on automated conversion of untargeted HRMS data into multiplexed targeted methods, as demonstrated for porcine liver [39]. A further development will be to assess whether topological communities carry discriminant chemical signatures, and to evaluate integrated structural annotation tools against independent reference data.

## Conclusion

CASCADE provides an evidence-guided framework for qualifying LC-MS/MS data, reconstructing candidate molecular entities and organizing their spectral relationships for chemical investigation. In the porcine-liver dataset, blank screening and ion-identity reconstruction yielded 993 representatives from 1,196 aligned features while preserving the source-ion evidence. Comparison with GNPS demonstrated substantial reorganization instead of a simple increase in network density. The recovery of singletons carrying the selected PEG-like product-ion pair, increased connectivity for selected cholane-like and PE/LPE-like signatures, and separation of 22 of 70 supernetwork edges carrying candidate acylcarnitine signatures illustrate the complementary roles of spectral similarity and analytical evidence. Retaining both the supernetwork and primary graph, together with the original ion and fragment records, makes these decisions accessible for inspection. Complementary topology and annotation tools allow further interrogation within the same environment. The main contribution of CASCADE is therefore to make the analytical basis of molecular-network reconstruction explicit and its chemical interpretation traceable.

## Availability and requirements

Project name: CASCADE

Project home page: https://gitlab.com/chemod/cascade

Operating system(s): Windows, macOS and Linux. Programming language: Python.

## Abbreviations

CCS: collision cross section
FBMN: feature-based molecular networking
GNPS: Global Natural Products Social Molecular Networking
IIMN: ion identity molecular networking
LC-IMS-MS/MS: liquid chromatography-ion mobility spectrometry-tandem mass spectrometry
MGF: Mscot Generic Format
PEG: polyethylene glycol
PPG: polypropylene glycol
PE: phosphatidylethanolamine
LPE: lysophosphatidylethanolamine
PC: phosphatidylcholine
LPC: lysophosphatidylcholine
SM: sphingomyelin
QC: quality control
RT: retention time.

## Supplementary information

Additional file 1. Experimental and computational methods, supplementary results, case studies, Figures S1–S5 and Tables S1–S5.

Additional file 2. Analysis scripts, study extracts, checksums, marker flags and numerical results for the archived graph comparison and retrospective screening.

## Declarations

### Availability of data and materials

The original MZmine CSV/MGF, archived GNPS-FBMN/IIMN exports (task f687339ae9ae4279b041556e074b9c49), CASCADE CCS-corrected Build log, scoring manifest, graph and audit exports, and figure-generation scripts underpin this analysis. Additional file 1 contains supplementary methods, results, figures and tables. Additional file 2 contains the numerical extracts required to repeat the graph comparison and marker analyses, but does not contain the original instrument acquisitions, full study metadata, CASCADE source distribution or downstream candidate databases.

### Ethics approval

This study is reported in accordance with the ARRIVE guidelines for reporting experiments involving animals. All animals received human care following the Guide for the Care and Use of Laboratory Animals (National Institutes of Health publication 86–23, revised in 1985). The experimental protocol was approved by the Institutional Animal Experimentation Committee of Claude Bernard University Lyon 1 (CEEA-55A; project number DR2020-27).

## Consent for publication

Not applicable.

## Authors’ contributions

**Y. Clément:** Conceptualization, Methodology, Investigation, Software, Validation, Formal analysis, Data curation, Visualization, Project administration, Writing -original draft, Writing - review & editing. **Isabelle André:** Investigation, Methodology, Writing - review & editing. **B. Riou:** Formal analysis, Writing - review & editing. **M. Nguyen:** Formal analysis, Writing - review & editing. **X. Müller:** Conceptualization, Methodology, Writing - review & editing. **C. Bouanchaud:** Formal analysis, Writing - review & editing. **P. Lantéri:** Supervision, Writing - review & editing. **J-Y. Mabrut:** Conceptualization, Methodology, Supervision, Writing - review & editing. **G. Rossignol:** Conceptualization, Methodology, Formal analysis, Writing - review & editing. **S. Ayciriex:** Funding acquisition, Resources, Writing - review & editing.

## Acknowledgements

The authors would like to thank the entire team from the *Ecole de Chirurgie de Lyon* for their support and all the members of CHEMOD platform.

## Scientific Contribution

CASCADE introduces an analytical reconstruction strategy in which feature qualification and ion identity resolution precede molecular network construction. Retention time, experimental collision cross section and MS/MS similarity are combined to reconstruct candidate molecular entities and their spectral relationships. By retaining both the spectral supernetwork and the analytically constrained primary network, CASCADE allows individual network connections to be examined against the experimental evidence underlying their retention, separation or eligibility for annotation transfer.

## References

1. Schmid R, Petras D, Nothias L-F, et al (2021) Ion identity molecular networking for mass spectrometry-based metabolomics in the GNPS environment. Nat Commun 12:3832. doi:10.1038/s41467-021-23953-9.

2. Schmid R, Heuckeroth S, Korf A, et al (2023) Integrative analysis of multimodal mass spectrometry data in MZmine 3. Nat Biotechnol 41:447–449. doi:10.1038/s41587-023-01690-2.

3. Smith CA, Want EJ, O’Maille G, Abagyan R, Siuzdak G (2006) XCMS: processing mass spectrometry data for metabolite profiling using nonlinear peak alignment, matching, and identification. Anal Chem 78:779–787. doi:10.1021/ac051437y.

4. Tsugawa H, Cajka T, Kind T, et al (2015) MS-DIAL: data-independent MS/MS deconvolution for comprehensive metabolome analysis. Nat Methods 12:523–526. doi:10.1038/nmeth.3393.

5. Röst HL, Sachsenberg T, Aiche S, et al (2016) OpenMS: a flexible open-source software platform for mass spectrometry data analysis. Nat Methods 13:741–748. doi:10.1038/nmeth.3959.

6. Li Z, et al (2018) Comprehensive evaluation of untargeted metabolomics data processing software in feature detection, quantification and discriminating marker selection. Anal Chim Acta 1029:50–57. doi:10.1016/j.aca.2018.05.001.

7. Lawson TN, Weber RJM, Jones MR, et al (2017) msPurity: automated evaluation of precursor ion purity for mass spectrometry-based fragmentation in metabolomics. Anal Chem 89:2432–2439. doi:10.1021/acs.analchem.6b04358.

8. da Silva RR, Vargas F, Ernst M, et al (2019) Computational removal of undesired mass spectral features possessing repeat units via a Kendrick mass filter. J Am Soc Mass Spectrom 30:268–277. doi:10.1007/s13361-018-2069-9.

9. Schiffman C, et al (2019) Filtering procedures for untargeted LC-MS metabolomics data. BMC Bioinformatics 20:334. doi:10.1186/s12859-019-2871-9.

10. Wang M, Carver JJ, Phelan VV, et al (2016) Sharing and community curation of mass spectrometry data with Global Natural Products Social Molecular Networking. Nat Biotechnol 34:828–837. doi:10.1038/nbt.3597.

11. Nothias L-F, Petras D, Schmid R, et al (2020) Feature-based molecular networking in the GNPS analysis environment. Nat Methods 17:905–908. doi:10.1038/s41592-020-0933-6.

12. Olivon F, Elie N, Grelier G, Roussi F, Litaudon M, Touboul D (2018) MetGem Software for the Generation of Molecular Networks Based on the t-SNE Algorithm. Anal Chem 90(23):13900–13908. doi:10.1021/acs.analchem.8b03099.

13. Kuhl C, Tautenhahn R, Böttcher C, Larson TR, Neumann S (2012) CAMERA: an integrated strategy for compound spectra extraction and annotation of liquid chromatography/mass spectrometry data sets. Anal Chem 84:283–289. doi:10.1021/ac202450g.

14. Broeckling CD, et al (2014) RAMClust: a novel feature clustering method enables spectral-matching-based annotation for metabolomics data. Anal Chem 86:6812–6817. doi:10.1021/ac501530d.

15. Zhang H, Zeng X, Yin Y, Zhu ZJ (2025) Knowledge and data-driven two-layer networking for accurate metabolite annotation in untargeted metabolomics. Nat Commun 16:8118. doi:10.1038/s41467-025-63536-6.

16. Coler EA, Melnik A, Lotfi A, Moradi D, Ahiadu B, Gomes PWP, Patan A, Charron-Lamoureux V, Dorrestein PC, Barnes S, Boginski V, Semenov A, Aksenov AA (2026) Ordering molecular diversity in untargeted metabolomics via molecular community networking. Cell Rep Methods 6:101468. doi:10.1016/j.crmeth.2026.101468.

17. Huber F, Verhoeven S, Meijer C, et al (2020) matchms -processing and similarity evaluation of mass spectrometry data. J Open Source Softw 5:2411. doi:10.21105/joss.02411.

18. Huber F, Ridder L, Verhoeven S, et al (2021) Spec2Vec: improved mass spectral similarity scoring through learning of structural relationships. PLoS Comput Biol 17:e1008724. doi:10.1371/journal.pcbi.1008724.

19. Bushuiev R, et al (2026) Self-supervised learning of molecular representations from millions of tandem mass spectra using DreaMS. Nat Biotechnol 44:630–640. doi:10.1038/s41587-025-02663-3.

20. Paglia G, Williams JP, Menikarachchi L, et al (2014) Ion mobility derived collision cross sections to support metabolomics applications. Anal Chem 86:3985–3993. doi:10.1021/ac500405x.

21. Brunet TA, De Boni R, Massias J, Rodrigues LFM, Rossignol G, Salvador A, Clément Y, Sorgi CA, Ayciriex S (2026) Confident Structural Annotation of Bile Acid Isomers Combining Electron-Activated Dissociation or Ion Mobility with High-Resolution Mass Spectrometry in Metabolomics. ACS Omega 11:21878–21889. doi:10.1021/acsomega.5c12361.

22. Gabelica V, et al (2019) Recommendations for reporting ion mobility mass spectrometry measurements. Mass Spectrom Rev doi:10.1002/mas.21585.

23. Ernst M, Kang KB, Caraballo-Rodríguez AM, et al (2019) MolNetEnhancer: enhanced molecular networks by integrating metabolome mining and annotation tools. Metabolites 9:144. doi:10.3390/metabo9070144.

24. van der Hooft JJJ, Wandy J, Barrett MP, Burgess KEV, Rogers S (2016) Topic modeling for untargeted substructure exploration in metabolomics. Proc Natl Acad Sci USA 113:13738–13743. doi:10.1073/pnas.1608041113.

25. Dührkop K, Nothias L-F, Fleischauer M, et al (2021) Systematic classification of unknown metabolites using high-resolution fragmentation mass spectra. Nat Biotechnol 39:462–471. doi:10.1038/s41587-020-0740-8.

26. Ruttkies C, Schymanski EL, Wolf S, Hollender J, Neumann S (2016) MetFrag relaunched: incorporating strategies beyond in silico fragmentation. J Cheminform 8:3. doi:10.1186/s13321-016-0115-9.

27. Schymanski EL, Jeon J, Gulde R, et al (2014) Identifying small molecules via high resolution mass spectrometry: communicating confidence. Environ Sci Technol 48:2097–2098. doi:10.1021/es5002105.

28. Rossignol G, Muller X, Brunet TA, Bidault V, Hervieu V, Clement Y, Ayciriex S, Mabrut JY, Salvador A, Mohkam K (2024) Comprehensive bile acid pool analysis during ex-vivo liver perfusion in a porcine model of ischemia-reperfusion injury. Sci Rep 14:2384. doi:10.1038/s41598-024-52504-7.

29. Keller BO, Sui J, Young AB, Whittal RM (2008) Interferences and contaminants encountered in modern mass spectrometry. Anal Chim Acta 627(1):71–81. doi:10.1016/j.aca.2008.04.043.

30. Traag VA, Waltman L, van Eck NJ (2019) From Louvain to Leiden: guaranteeing well-connected communities. Sci Rep 9:5233. doi:10.1038/s41598-019-41695-z.

31. Hester TH, McCraney KK, Castillo DE, Goebbert DJ (2013) The sequential dissociation of protonated polyethylene glycols. J Mass Spectrom 48:459–464. doi:10.1002/jms.3177.

32. Shi M, Jiang Q, Lu D, et al (2022) Quantitative analysis of polypropylene glycol polymers by liquid chromatography tandem mass spectrometry based on collision induced dissociation technique. J Chromatogr A 1676:463214. doi:10.1016/j.chroma.2022.463214.

33. Qiao X, Ye M, Liu CF, Yang WZ, Miao WJ, Dong J, Guo DA (2012) A tandem mass spectrometric study of bile acids: interpretation of fragmentation pathways and differentiation of steroid isomers. Steroids 77:204–211. doi:10.1016/j.steroids.2011.11.008.

34. Babu AF, Koistinen VM, Turunen S, Solano-Aguilar G, Urban JF Jr, Zarei I, Hanhineva K (2022) Identification and distribution of sterols, bile acids, and acylcarnitines by LC-MS/MS in humans, mice, and pigs-a qualitative analysis. Metabolites 12:49. doi:10.3390/metabo12010049.

35. Hsu FF, Turk J (2009) Electrospray ionization with low-energy collisionally activated dissociation tandem mass spectrometry of glycerophospholipids: mechanisms of fragmentation and structural characterization. J Chromatogr B 877:2673–2695. doi:10.1016/j.jchromb.2009.02.033.

36. Köfeler HC, Eichmann TO, Ahrends R, et al (2021) Quality control requirements for the correct annotation of lipidomics data. Nat Commun 12:4771. doi:10.1038/s41467-021-24984-y.

37. Yan X, Markey SP, Marupaka R, Dong Q, Cooper BT, Mirokhin YA, Wallace WE, Stein SE (2020) Mass spectral library of acylcarnitines derived from human urine. Anal Chem 92:6521–6528. doi:10.1021/acs.analchem.0c00129.

38. Dalla Valle N, Franceschi P, Garcia-Aloy M, Robatscher P, Oettl S, Oberhuber M (2026) Neutral molecular networks: Polarity-independent tool for mass spectrometry data. Anal Chim Acta 1415:345708. doi:10.1016/j.aca.2026.345708.

39. De Boni R, Rossignol G, Arquier D, Joseph B, Fournet G, Lemoine J, Randon J, Ayciriex S, Clement Y, Salvador A (2026) Scout-triggered MRM from untargeted data: An R-based strategy for multiplexed targeted metabolomics. Talanta 307:129865. doi:10.1016/j.talanta.2026.129865.

