## Supplementary information for "CASCADE: Evidence-Guided Reconstruction for Analytically Constrained Molecular Networking"

* Correspondence: yohann.clement@univ-lyon1.fr


### Additional file 1. Supplementary information

#### Experimental methods

We used liver biopsies collected in the porcine study of hepatic ischaemia-reperfusion injury, preservation and perfusion described by Rossignol et al. [1]. Fisher Scientific (Strasbourg, France) supplied LC-MS-grade water, acetonitrile (ACN) and methanol (MeOH). Ammonium formate and formic acid came from Sigma-Aldrich (Saint-Quentin-Fallavier, France). The Metabolomics QReSS kit (MSK-QReSS-KIT, Cambridge Isotope Laboratories Inc., Tewksbury, MA, USA) provided stable isotope-labelled internal standards.

Liver biopsies were processed individually on dry ice. Approximately 100 mg of tissue were cut using a cold blade, accurately weighed, and transferred into CK14 Precellys® lysing kit tubes (Bertin Technologies). Samples were homogenised in cold $H_2O$/MeOH (1:3.2, v/v), with the extraction volume adjusted to the tissue mass at 52.5 µL per 10 mg of tissue. Homogenisation was performed using a Precellys® bead-beating homogeniser for two cycles of 30 s at 6,000 rpm, separated by a 10 s pause. After centrifugation at 12,000 rpm for 5 min, 200 µL of supernatant were collected. Cold MeOH (226 µL) and 4 µL of QReSS internal standard solution were then added. The extracts were evaporated to dryness under a nitrogen stream. Dried extracts were reconstituted in ACN/$H_2O$ (20:80, v/v), with the volume adjusted to the initial tissue mass at 210 µL per 100 mg of biopsy.

Samples were vortexed and transferred to LC-MS vials. Pooling 10 µL aliquots from each of the 85 sample extracts provided a quality control (QC) sample. Procedural blanks followed the extraction protocol without tissue. The sequence comprised 85 sample injections in randomised order, six pooled QC injections and eight procedural blanks distributed throughout the run, for 99 injections in total.

### Liquid chromatography

Chromatographic separation was performed using an Elute PLUS LC system (Bruker Daltonics, Bremen, Germany) equipped with a Luna Omega Polar C18 column (100 × 2.1 mm, 3.5 µm, 100 Å; Phenomenex) and a SecurityGuard ULTRA Polar C18 guard cartridge. The column temperature was maintained at 40 °C. The mobile phases consisted of water containing 10 mM ammonium formate and 0.1% (v/v) formic acid (solvent A) and acetonitrile containing 0.1% (v/v) formic acid (solvent B). The flow rate was set to 400 µL/min. The chromatographic gradient consisted of an initial 1 min isocratic hold at 0% B, followed by a linear increase to 100% B over 10 min. The column was then washed at 100% B for 1.5 min and re-equilibrated at 0% B for 2 min. The specified segments account for 14.5 min of the reported 15 min run. The available description does not allocate the remaining 0.5 min to a specific segment. The autosampler temperature was maintained at 4 °C, and the injection volume was 10 µL.

### Ion mobility and tandem mass spectrometry

Trapped ion mobility spectrometry coupled with tandem mass spectrometry (TIMS-MS/MS) analyses were performed using a timsTOF fleX mass spectrometer (Bruker Daltonics, Bremen, Germany) equipped with an electrospray ionisation (ESI) source. Data were acquired in both positive and negative ionisation modes using Parallel Accumulation-Serial Fragmentation (PASEF). The end plate offset was 500 V and the capillary voltage was 4.5 kV in positive mode and 3.6 kV in negative mode. The nebuliser pressure was 2.2 bar and the drying gas flow was 10 L/min at 220 °C. Mass spectra were acquired over an m/z range of 20-1,300, with an inverse ion mobility ($1/K_0$) range of 0.45-1.45 $V·s/cm^2$. Both ramp and accumulation times were set to 100 ms, resulting in a 100% duty cycle and a ramp rate of 9.42 Hz. The acquisition method consisted of two PASEF ramps, resulting in a total scan time of 0.53 s. The reported maximum precursor charge for acquisition was 1, with a precursor repetition intensity threshold of 100 and a target intensity of 4,000. Active exclusion was applied for 0.1 min. Fragmentation was performed using two collision energies of 20 and 50 eV.

Internal mass and ion mobility calibrations were performed for each injection using a 20 µL loop filled with a mixture of ESI Tuning Mix (Agilent Technologies) and sodium formate adducts. The calibration mixture was injected at the beginning of each chromatographic run, before the column dead time, to avoid co-elution with sample analytes. Acquisition methods were developed using Bruker TIMSControl v6, and chromatograms, mobilograms, and mass spectra were visualized using Bruker Compass DataAnalysis v6.1.

### MZmine processing and analytical exports

Raw LC-TIMS-MS/MS data acquired in data-dependent acquisition (DDA-PASEF) mode were processed using MZmine v4.1, separately for positive and negative ionisation modes. Mass detection was performed using absolute noise thresholds of 1,000 for MS1 frames, 200 for individual mobility scans, and 50 for MS/MS spectra. Extracted ion chromatograms were constructed using the ADAP Chromatogram Builder with an m/z tolerance of 0.003 Da or 10 ppm, a minimum of eight consecutive MS1 scans, and a minimum absolute peak height of 10,000. Chromatographic signals were smoothed using a Gaussian filter and subsequently resolved using the Local Minimum Resolver algorithm, with a chromatographic threshold of 90%, a minimum peak-to-edge intensity ratio of 2, and a peak duration range of 0.06-0.50 min. Detected features were expanded into the ion mobility dimension using the IMS Expander module (0.003 Da or 15 ppm), followed by mobilogram smoothing and resolving, requiring a minimum of ten mobility data points per feature. DDA MS/MS spectra were associated with their corresponding precursor features based on accurate mass, retention time, and ion mobility. Isotopic redundancy was reduced through $^{13}C$ isotope filtering. Features were aligned across samples using the Join Aligner algorithm, with tolerances of 0.003 Da or 10 ppm, 0.10 min, and 0.010 $V·s/cm^2$ for m/z, retention time, and inverse ion mobility, respectively. Duplicate feature filtering and gap filling were subsequently performed.

The positive-ion CSV contained m/z, RT, CCS, ion-group assignments and integrated peak areas. Its SHA-256 digest matched that of the GNPS quantification table. The processing protocol specified a 20% limit on missing values and a 30% limit on the pooled-QC relative standard deviation after robust spline correction. The export alone does not establish the order or effect of these filters.

Although the acquisition method specified two collision energies, all 1,191 exported spectra carried the field COLLISION_ENERGY=[20.0]. Of these, 1,178 were labelled SAME_ENERGY and 13 PASEF_SINGLE. The MGF file recorded charge 1 for 1,086 spectra and charge 2 for 103 spectra, with two values missing. We used the exported charge labels for screening. The metadata do not establish the charge or energy selected for each individual scan.

For each feature we calculated the mean peak area separately for the 85 sample injections and the eight procedural blanks, excluding all six QC injections. The 55 features with a sample mean below five times the blank mean were still present in the input table. We therefore attributed their exclusion to the CASCADE qualification step. Both means and the archived exclusion flag for each feature are available in Additional file 2.

For the ion groups in Table S1 we calculated Pearson correlations between pairs of peak-area profiles in the original column order. Each sample injection contributed one observation, including repeated injections. The 85 observations per ion therefore cannot be interpreted as a count of independent animals.

### GNPS data and parameters

The archived GNPS feature-based molecular networking task [2] used release 28.2. The task identifier is f687339ae9ae4279b041556e074b9c49. Its archive contains both the feature graph and the graph collapsed by ion identity. The recorded precursor and fragment tolerances were 0.02 Da, with a minimum cosine of 0.70, at least six matched peaks, a mutual top ten and a maximum component size of 100. Precursor and spectral window filtering were enabled. GNPS library search used a score threshold of 0.70, at least six matched peaks and one reported result per query, with analogue search disabled. The archived results did not provide a basis for comparing identification performance. CASCADE searched its own reference libraries independently (S4).

### Computational methods

#### S1. Optional topology and fragment support

CASCADE supports community detection with Leiden through igraph and leidenalg [3]. For the present analysis we used the full primary component without further subdivision. To count a product ion as supported, we required a direct match between the focal spectrum and a neighbour, together with an independent direct match on an edge joining two other members of the same component. A shifted match alone could not establish the presence of the same product ion. The global support fraction counts distinct eligible peers participating in supporting peer-peer edges, divided by the number of eligible peers other than the focal node. The review used a minimum support of 0.50 and a matching tolerance bounded by 0.02 Da and the recorded edge tolerance. Product ions had to reach 1% of the base peak and lie below precursor m/z minus 0.5. For example, 13 of the 14 peers of 42501 supported m/z 81.069233, giving 92.9% support.

#### S2. Candidate and anchor review

ARGOS (Anchor-guided Ranking of Graph-associated Organic Structures) ranks candidates separately for each ion hypothesis using a Python implementation derived from MetFrag [4]. A second monoisotopic ion with a different, compatible assignment can corroborate a neutral mass within 10 ppm. An incompatible charge, polarity or local ion assignment precludes the use of an anchor. Identification against an authentic standard requires evidence beyond a library record.

The implementation uses RDKit molecular graphs, top-down bond cleavage and bounded hydrogen shifts. In the exploratory run we limited fragmentation to depth two. For unresolved singly charged precursors in positive mode, ARGOS considers protonated, sodiated, potassiated and ammoniated forms. The resulting candidate ranks are conditional on the assumed ion form and leave the experimental ion assignment unchanged.

Anchor-guided review compares chirality-aware Morgan fingerprints (radius two, 2,048 bits) using Tanimoto similarity. Strong support requires at least four explained product ions and 30% of the experimental intensity, complete fragmentation evidence and, when enabled, a compatible elemental difference. Conflicting anchors block guidance. The Python implementation has not been shown to reproduce the original Java engine. CASCADE retains candidate records for inspection even when they fail an anchor criterion. Structure transfer requires an authentic-standard anchor, a directly admissible edge and a compatible unique mass shift. A class proposal requires independent diagnostic support in the target. Transfer eligibility alone is insufficient to assign an identity.

### S3. Optional AI review

CASCADE allows users to export a structured evidence package containing experimental MS/MS spectra, ion-identity assignments, network membership, matched product ions, fragmentation-rule evidence and analytical provenance. This package can be submitted to an external large language model (LLM) to assist in the interpretation of molecular networks, the comparison of fragmentation patterns and the generation of structural hypotheses. AI-generated interpretations must be critically assessed against the available experimental evidence and do not constitute validated molecular identifications. This optional functionality was not used for network construction or the chemical evaluation reported in this study.

### S4. Exploratory evaluation after Build

Identify, ARGOS and Propagate operated on the fixed primary graph. Identify searched MSMS-Pos-GNPS, GNPS-BILE-ACID-MODIFICATIONS, GNPS-ION-MOBILITY-LIBRARY and Bile_acids_EAD_BACSMLS. The search used modified cosine $\geq 0.70$, a 15-ppm precursor window and six significant matched fragments for potential anchors. Review records could be retained with four matched fragments subject to coverage and quality checks. MoNA was not queried in this analysis. Propagate used a library score threshold of 0.75, independent ion compatibility and a maximum of two hops. ARGOS used a local SQLite index, a 20-ppm precursor window, at most 20 candidates per ion hypothesis and fragmentation depth two. The batch threshold for anchor similarity was 0.25. The interactive default of 0.35 did not govern these results. Online PubChem search was disabled.

The exploratory selection comprised the component containing 42501 and two further components of 3-20 representatives with the largest numbers of potential library anchors, resolving ties by size and identifier. The first is network 7 (N_b916ffc06b3e). The preserved aggregate results do not identify the other two components or uniquely specify the library and structure-index snapshots. These results describe the exploratory run and cannot support an independent ranking benchmark.

Identify retained 33 records, comprising 16 reference-spectrum matches and 17 candidate or analogue records. One of six potential anchors failed the 0.75 score threshold and five failed the ion compatibility check. Propagate authorised no new annotation. Four records in network 7 referred to glycochenodeoxycholic acid. None qualified as an ARGOS anchor. Across 45 representatives in the three selected components, ARGOS evaluated 231 candidate-ion records for 42 features. Three records had supported primary ion hypotheses. None qualified for anchor guidance or produced a family consensus. For 42501, seven observed product ions had peer support, including m/z 95.084479 in 11/14 peers and 159.115242 in 9/14. The local index yielded no scoreable candidate.

### S5. Comparison of archived graphs

For each CASCADE node we recovered the selected feature ID from rep_fid and the source ions from member_feature_ids. We removed self-loops, counted each unordered pair once and retained isolated nodes. Native contexts include every GNPS-FBMN component that contains at least one source ion of the selected CASCADE region. For edge comparisons we induced the GNPS-FBMN subgraph on the same 993 representative IDs as the CASCADE graphs. An edge between two other members of their ion groups did not count as an edge between those representatives. We calculated the Jaccard index as intersection size divided by union size. All 1,142 primary edges were present in the supernetwork.

For ion grouping we restricted the GNPS field Annotated Adduct Features ID to the 1,136 source ions. Within each non-empty group, all unordered pairs of distinct ions were enumerated. We applied the same rule to CASCADE membership. The two sets contained 452 and 212 pairs, respectively, with 116 in common.

### S6. Retrospective screening of fragmentation signatures

We repeated the screen on the original centroid peak lists using the exact decimal targets in Table S5. For each spectrum we retained peaks at or above 1% of its own maximum intensity, without network-specific window filtering. For target t, an observation x qualified when $|x - t| \leq t \times 20 \times 10^{-6}$. A separate analysis used $|x - t| \leq 0.02$ Da. For a neutral loss, x was the original MGF precursor m/z minus the product-ion m/z, restricted to explicit charge +1. Among the 993 representatives, 890 had charge 1 and 102 had charge 2. Feature 10297 lacked a charge field. Both PE/LPE and glutathione analyses therefore used 890 eligible representatives. An edge required two eligible endpoints. For the purine screen, either product ion sufficed at each endpoint. The other screens required both markers. An individual spectrum could satisfy several signatures.

Figures S2-S4 distinguish the matches recorded during Build from those found in the retrospective screen. The markers_json field of CASCADE_MS2_family_evidence.csv reports matches for the assigned rule family. An empty list can therefore occur even if the original spectrum contains a peak at the target m/z. We compared these records with the label-independent screen in build_vs_screen.csv, which uses its own eligibility criteria and target values.

At 20 ppm, changing the target from m/z 44.0495 to 44.049 while retaining the same PE/LPE neutral loss excluded features 9142, 10829 and 47239 and reduced the number of positive primary edges from 77 to 68. We used m/z 44.0495 throughout.

### Supplementary results and figures

The native GNPS panels include the full components intersecting the corresponding source ions. The main text compares induced subgraphs on matched representatives. Rule counts during Build and retrospective signature counts have separate definitions in S6.

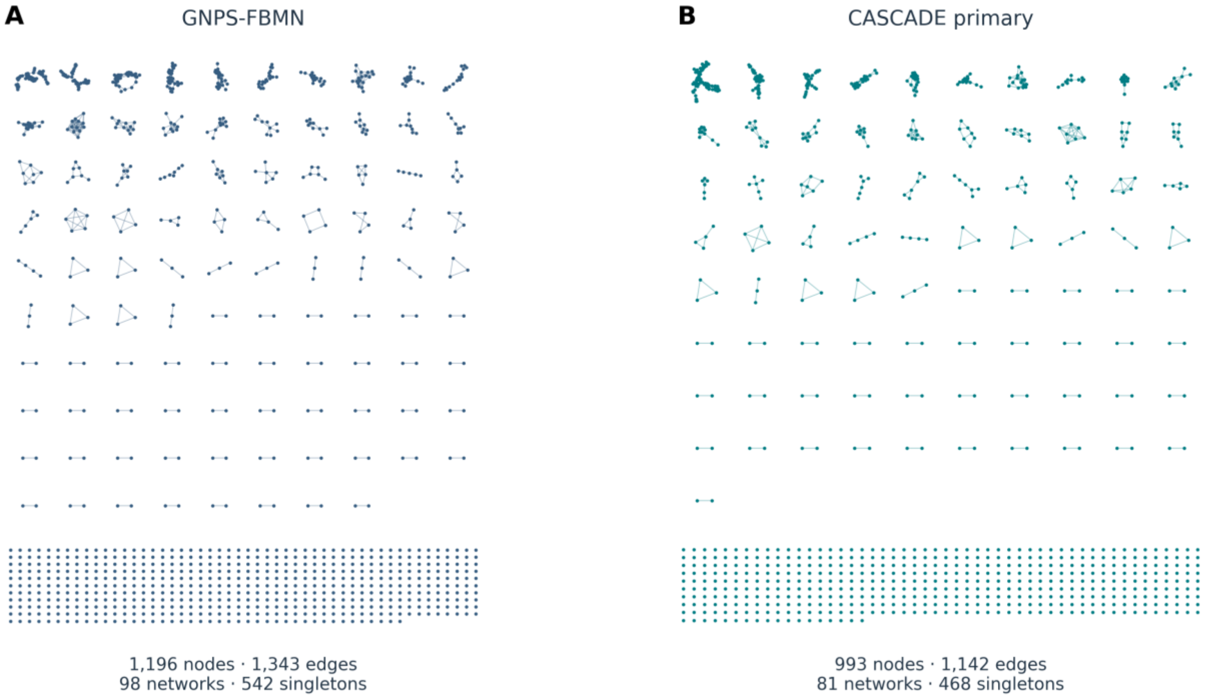


**Figure S1.** Native GNPS-FBMN and CASCADE primary graphs. (A) GNPS contains 1,196 features and 1,343 non-self edges. (B) CASCADE contains 993 representatives and 1,142 edges. Layouts were generated separately. The native populations differ. Figure 4 of the main text compares matched IDs.

In the CASCADE supernetwork, the component containing feature 40618 comprised 43 representatives joined by 142 edges. The corresponding native GNPS components contained 59 features and 155 edges. Restricting GNPS to the same 43 representatives yielded 109 edges in seven components. In the primary graph these representatives formed 11 components with 95 edges, including five isolated representatives. The median modified cosine was 0.9346 for the 95 retained links and 0.9064 for the 47 separated links. The corresponding median absolute RT differences were 0.583 and 1.774 min. The RT difference is descriptive because the algorithm uses RT discontinuities to define regions. The file partition_40618.csv lists all 142 edges, including the 47 with primary = 0. The representative ID distinguishes this case from a second 43-node component with 134 edges.

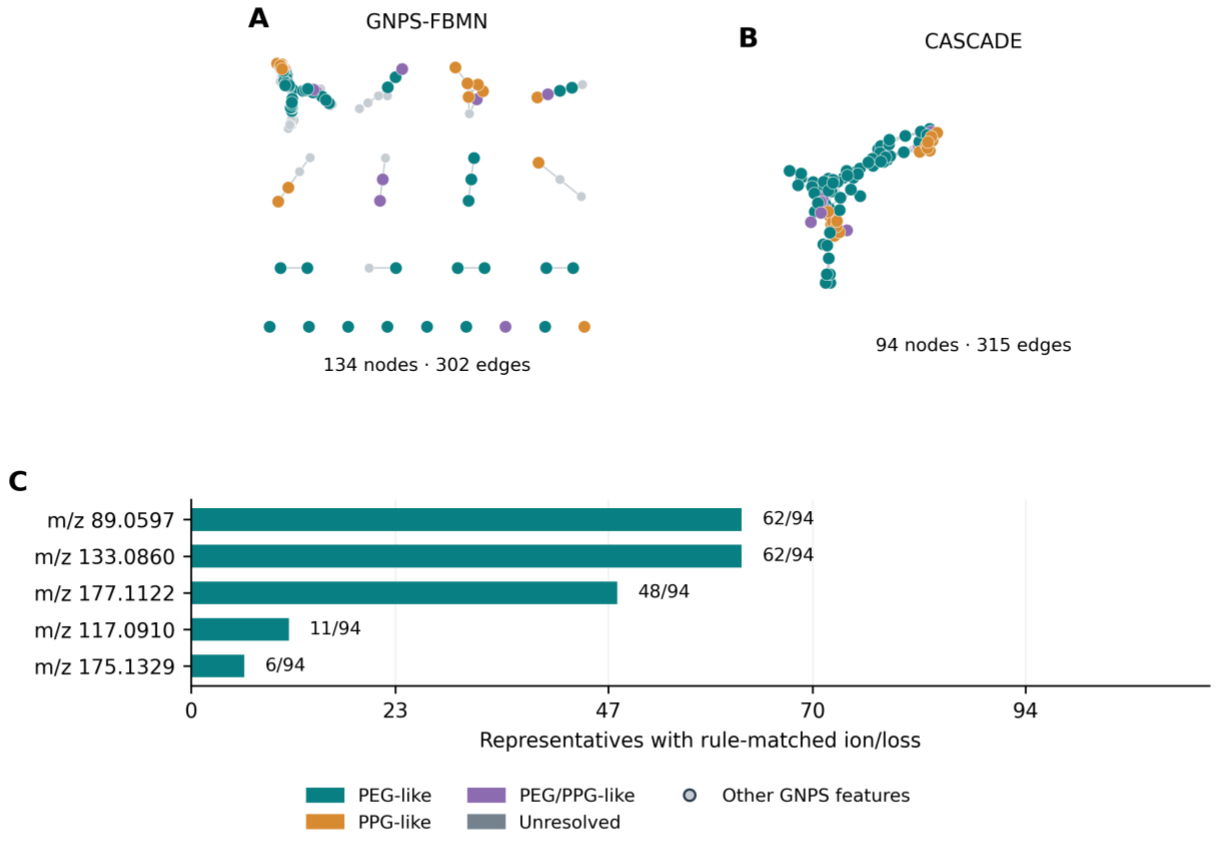


**Figure S2.** Polyether-like region containing 22534. (A) Native GNPS context. (B) CASCADE primary graph. Colours project provisional CASCADE categories onto source features. Pale grey denotes other GNPS features. (C) Counts of individual product ions recorded during Build. The independently laid out graphs show different populations.

In panel C, Build recorded each PEG-like ion in 62 of the 94 representatives. All 62 also satisfied the paired retrospective screen, which identified 24 additional spectra. The corresponding 86 double positives account for 179 of 205 matched GNPS edges and 275 of 315 primary edges. Both proportions round to 87.3%. The PPG pair occurred in 44 of the 94 spectra. In the separate 40-node primary component containing 38582, 36 spectra carried the PEG pair and 31 carried the PPG pair. On those 40 IDs, PEG-positive edges increased from 51 to 110 and PPG-positive edges from 42 to 88, out of 55 GNPS and 123 primary edges. The two marker pairs can occur together. A repetitive fragmentation pattern can motivate a review of potential background sources, but establishing its origin requires evidence beyond the network.

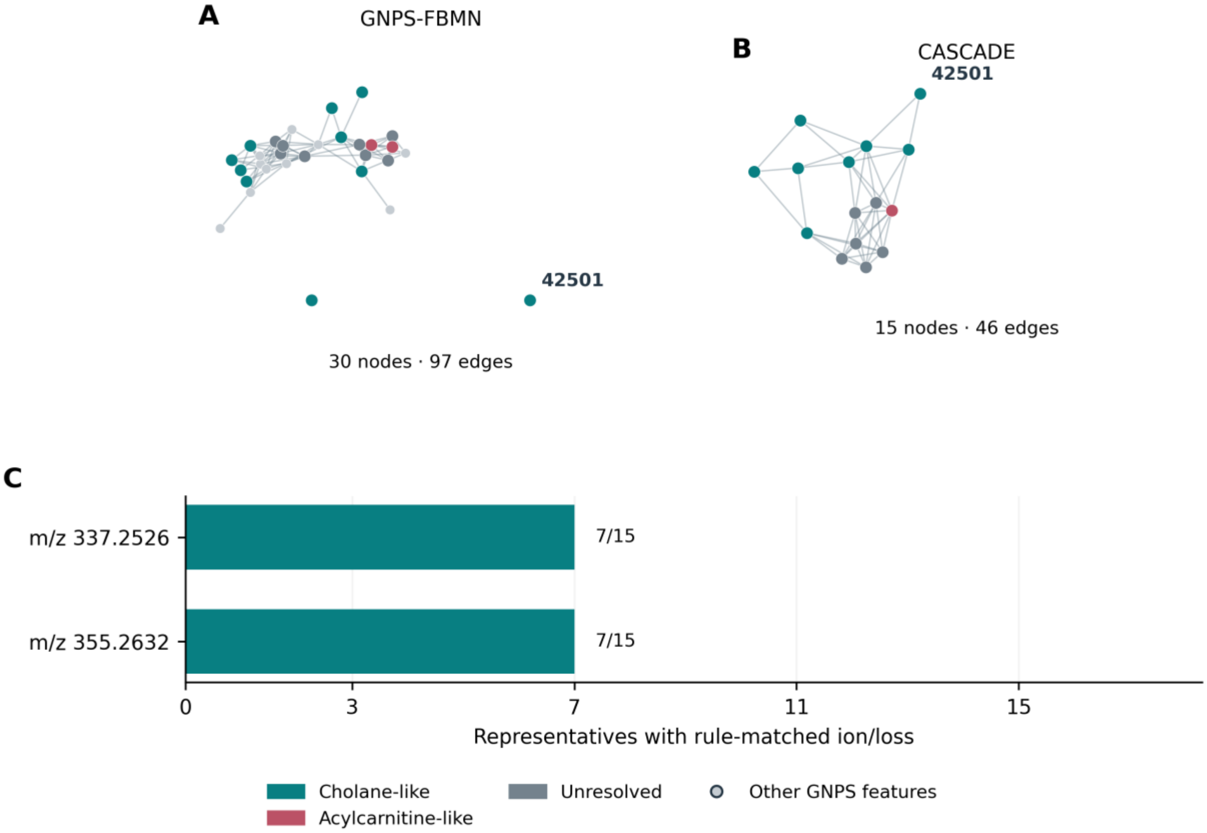


**Figure S3.** Cholane-like region containing 42501. (A) Native GNPS components intersecting 20 source ions, including the original singleton 42501. (B) Primary component N_b916ffc06b3e. Colours indicate provisional rule assignments. Pale grey denotes additional GNPS features. (C) Each marker appears in seven Build records. Figure 6 of the main text compares the 15 matched identifiers and shows the experimental spectra.

Of the 15 representatives, eight had a cholane-like proposal, six had no recorded proposal and one had an acylcarnitine-like proposal. The retrospective screen added 37165 and 40026 to the seven representatives with both recorded markers. Of the 16 primary positive edges, nine were specific to CASCADE. One of the eight positive GNPS edges was absent from the primary graph.

The spectra of features 42479 and 42501 shared several product ions, including the pairs at m/z 93.069216/93.069128, 105.068948/105.069055 and 319.239127/319.239037. The two shifted pairs were 412.280282/355.258667 and 413.283730/356.262003. With all eight matched pairs held fixed, the first shifted pair contributed 1.0000 to the summed intensity products of 2.4118, accounting for 41.5% of the cosine numerator. The original precursor m/z values were

430.29000 and 373.26896. CASCADE used calibrated values of 430.294811 and 373.273132 for scoring. Table S2 separates the native GNPS degree from degree on the matched identifiers.

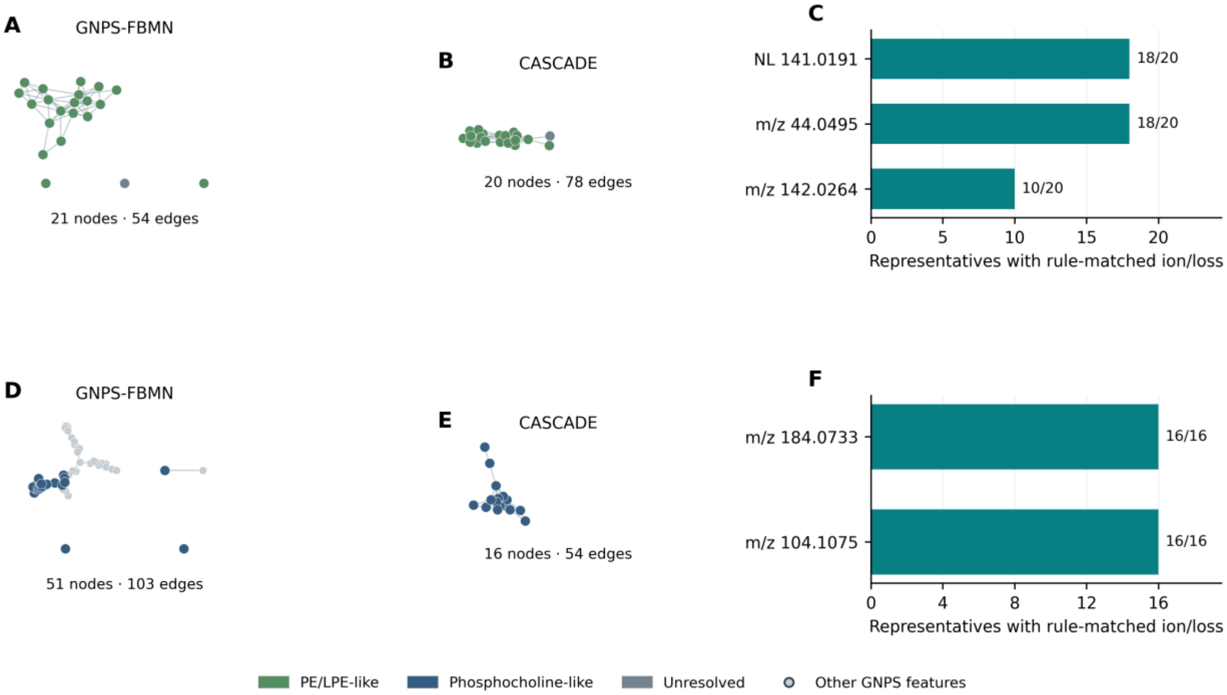


**Figure S4.** Lipid signatures. (A-C) PE/LPE region containing 49325. (D-F) Phosphocholine region containing 45475. The left panels show native GNPS contexts. Middle panels show primary components. Right panels show recorded Build markers. Colours project provisional categories onto GNPS features, with pale grey indicating additional features. NL denotes neutral loss.

The selected loss of 141.0191 Da is compatible with phosphoethanolamine [5, 6]. Panel C shows two Build targets rounded for display. The archived targets are 141.019094 Da and m/z 44.049475. Each appears in 18 of the 20 records. The retrospective screen used Table S5 on all eligible spectra. Feature 49325, which had an empty Build marker list, supplied the nineteenth positive. Feature 50431 remained negative. All 54 edges on the matched GNPS identifiers were positive. Of 78 primary edges, 76 were positive (97.4%). Two representatives that were isolated in native GNPS, including 49325, gained neighbours.

Phosphatidylcholine (PC), lysophosphatidylcholine (LPC) and sphingomyelin (SM) can all produce the two phosphocholine-related ions shown in panel F [5, 6]. All 16 representatives in the region containing 45475 and all 11 in the region containing 45613 carried both ions. On matched identifiers, the number of positive edges increased from 52 to 54 in the first region and from 37 to 45 in the second. Among source ions the respective fractions were 20/24 and 15/18, compared with 8/27 and 25/47 among additional features in the native GNPS contexts.

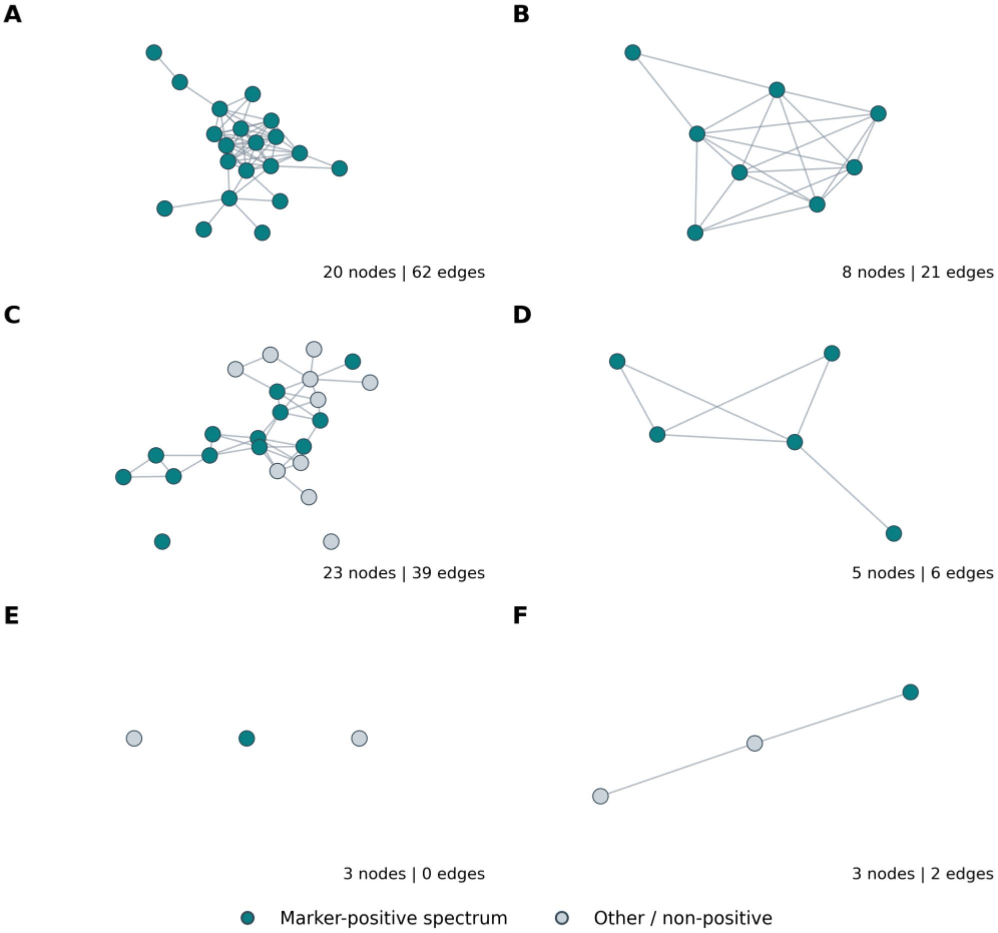


**Figure S5.** Additional signatures at 20 ppm and ≥1% relative intensity. Left panels show native GNPS components, right panels the primary graphs. Teal denotes a positive spectrum. (A, B) Acylcarnitine pair, region containing 45826. (C, D) Purine marker, region containing 7971. (E, F) Glutathione pair at charge +1 on IDs 9279, 9982 and 9983. Only 9982 satisfied both criteria.

All 20 spectra in the native GNPS acylcarnitine component carried the selected pair [7, 8], including the 12 outside the eight-node region in B. On those eight IDs the edge counts were 13 and 21. For purines, all five primary representatives carried at least one marker. Positive edges increased from three to six locally and fell from 23 to 22 globally.

Five representatives satisfied both glutathione criteria at 20 ppm. Their precursor m/z values ranged from 371.60021 to 580.33483, excluding a residual signal at the recorded precursor itself as the explanation for m/z 308.0911. None of the five shared an edge with another positive representative.

### Supplementary tables

**Table S1.** Source-ion evidence in three grouping examples. GNPS group numbers derive from the ion-group field. CASCADE ion forms are hypotheses. CCS values are experimental. The corresponding MS1 profiles and pairwise correlations are included in Additional file 2.

| ID | GNPS group | CASCADE rep. | Ion form | Calibrated m/z | RT (min) | CCS ($Å^2$) |
|---|---|---|---|---|---|---|
| 37513 | 76 | 37540 | $[M+H-H_2O]+$ | 448.305606 | 6.822142 | 203.24 |
| 37540 | 76 | 37540 | $[M+H]+$ | 466.316420 | 6.822835 | 203.01 |
| 37603 | 76 | 37609 | $[M+NH_4]+$ | 483.342875 | 6.825271 | 212.01 |
| 37609 | 76 | 37609 | $[M+H]+$ | 466.316361 | 6.825212 | 212.26 |
| 37612 | 76 | 37609 | $[M+Na]+$ | 488.298232 | 6.825998 | 209.94 |
| 37613 | 76 | 37609 | $[M+H-H_2O]+$ | 448.305619 | 6.825467 | 212.48 |
| 47032 | 103 | 47034 | $[M+K]+$ | 582.295861 | 9.016100 | 243.59 |
| 47033 | 103 | 47034 | $[M+Na]+$ | 566.321750 | 9.014955 | 241.43 |
| 47034 | 103 | 47034 | $[M+H]+$ | 544.339893 | 9.014768 | 236.70 |
| 949 | 4 | 1039 | $[M+K]+$ | 291.974501 | 0.695165 | 156.93 |
| 1039 | 5 | 1039 | $[M+Na]+$ | 276.000608 | 0.700381 | 155.69 |
| 972 | 5 | 972 | Unassigned | 276.000587 | 0.697429 | 167.68 |
| 1034 | 5 | 1034 | Unassigned | 260.026691 | 0.699593 | 154.77 |

GNPS group 76 contains two protonated ions and two dehydrated ions. The paired CCS differences support separate populations despite closely aligned retention times. The six source ions form two CASCADE groups. The Pearson correlation across the 85 sample injections for 37540 and 37609 was 0.969906.

Both workflows assigned the same three ions to the group represented by 47034 (GNPS group 103). The proposed potassium, sodium and protonated forms differ in their CCS values. The 2% threshold used to compare identical ion forms does not apply across these adducts.

In the final four rows, CASCADE links 949 to 1039 across GNPS groups 4 and 5, while retaining 972 separately despite its proximity to 1039 in m/z and RT. The ion forms of 972 and 1034 remain unresolved.

**Table S2.** Primary region containing 42501. Full GNPS degree counts all neighbours in the original graph. Matched GNPS and primary degrees use the same 15 nodes. A dash denotes no recorded rule proposal. The sums of matched degrees are 48 and 92, corresponding to 24 and 46 undirected edges.

| ID | Calibrated m/z | RT (min) | Full GNPS | Matched GNPS | Primary | Rule proposal |
|---|---|---|---|---|---|---|
| 37165 | 481.32702 | 6.7654 | 6 | 3 | 3 | Cholane-like |
| 38747 | 450.32110 | 6.9807 | 10 | 4 | 7 | — |
| 39982 | 432.31052 | 7.1792 | 9 | 3 | 9 | Acylcarnitine-like |
| 40026 | 432.31069 | 7.1820 | 7 | 4 | 9 | — |
| 40038 | 450.32127 | 7.1825 | 10 | 4 | 7 | — |
| 40055 | 450.32130 | 7.1827 | 10 | 5 | 7 | — |
| 41024 | 448.30568 | 7.3396 | 8 | 5 | 8 | Cholane-like |
| 41039 | 448.30549 | 7.3432 | 2 | 1 | 7 | Cholane-like |
| 42089 | 465.33216 | 7.4941 | 6 | 2 | 3 | Cholane-like |
| 42479 | 430.29481 | 7.6065 | 1 | 1 | 5 | Cholane-like |
| 42491 | 465.33214 | 7.6081 | 6 | 3 | 4 | Cholane-like |
| 42501 | 373.27313 | 7.6131 | 0 | 0 | 2 | Cholane-like |
| 43565 | 432.31081 | 7.9029 | 9 | 4 | 8 | — |
| 43593 | 450.32144 | 7.9054 | 10 | 4 | 7 | — |
| 43905 | 465.33216 | 8.0403 | 8 | 5 | 6 | Cholane-like |

**Table S3.** Precursor matches to the background list derived from Keller et al. [9]. The blank-associated column is a subset of the mass matches. Feature 9263 was flagged from a fragment and is excluded from this table.

| Candidate | Mass matches | Also blank-associated |
| --- | --- | --- |
| PEG | 14 | 7 |
| PPG | 6 | 4 |
| Polysiloxane | 2 | 0 |
| ACN | 1 | 0 |
| Oleamide | 1 | 0 |
| BHA | 1 | 0 |
| TPO | 1 | 0 |
| Triton, reduced | 1 | 0 |
| Total | 27 | 11 |

BHA, butylated hydroxyanisole. TPO, diphenyl(2,4,6-trimethylbenzoyl)phosphine oxide. ACN, acetonitrile.

**Table S4.** Positive edges across matched networks. G denotes induced GNPS-FBMN, S the spectral supernetwork and P the primary graph. The first three counts use 0.02 Da and the next three use 20 ppm. The last column gives the percentage change from G to P at 20 ppm. A dash indicates a zero denominator.

| Signature | G<br>0.02 Da | S<br>0.02 Da | P<br>0.02 Da | G<br>20 ppm | S<br>20 ppm | P<br>20 ppm | Change<br>(%) |
| --- | --- | --- | --- | --- | --- | --- | --- |
| PEG | 287 | 423 | 410 | 284 | 418 | 407 | +43.3 |
| PPG | 132 | 250 | 237 | 128 | 244 | 231 | +80.5 |
| Cholane | 11 | 24 | 16 | 11 | 24 | 16 | +45.5 |
| PE/LPE | 59 | 81 | 81 | 55 | 77 | 77 | +40.0 |
| Phosphocholine | 113 | 131 | 111 | 111 | 129 | 109 | −1.8 |
| Acylcarnitine | 66 | 71 | 49 | 66 | 70 | 48 | −27.3 |
| Phthalate | 22 | 23 | 23 | 0 | 0 | 0 | - |
| Purine | 112 | 103 | 91 | 23 | 29 | 22 | −4.3 |
| Glutathione | 0 | 0 | 0 | 0 | 0 | 0 | - |

The PE/LPE and glutathione rows use 1,035, 1,228 and 1,005 evaluable edges in G, S and P. Other rows use 1,086, 1,367 and 1,142. The purine rule accepts either marker at each endpoint.

**Table S5.** Exact targets for the retrospective reanalysis. PI denotes product-ion m/z and NL denotes neutral loss in Da. A loss requires explicit precursor charge +1. Both endpoints must satisfy the spectrum rule independently. The signatures can overlap.

| Signature | Target 1 | Target 2 | Spectrum rule |
| --- | --- | --- | --- |
| PEG-like | PI 89.0597 | PI 133.0860 | Both |
| PPG-like | PI 117.0910 | PI 175.1329 | Both |
| Cholane-like | PI 337.2526 | PI 355.2632 | Both |
| PE/LPE-like | PI 44.0495 | NL 141.0191 | Both, $z = +1$ |
| Phosphocholine | PI 184.0733 | PI 104.1075 | Both |
| Acylcarnitine-like | PI 85.0284 | PI 60.0808 | Both |
| Phthalate window | PI 149.0233 | PI 167.0339 | Both |
| Purine-like | PI 136.0618 | PI 152.0567 | Either |
| Glutathione | PI 308.0911 | NL 129.0426 | Both, $z = +1$ |

The screen used the phthalate_149 and phthalate_167 targets in diagnostic_fragments.csv. The peak at m/z 149.03035 in spectrum 9263 lies approximately 47 ppm above 149.0233. It passes the absolute window and fails the 20 ppm window. Across the primary graph, the count fell from 23 positive edges to zero. A wide-window match alone cannot confirm a specific plasticiser or its origin.

### Reproducibility records

Additional file 2 contains the numerical extracts from the CASCADE v2.0.6 run recorded on 2 December 2026 at 11:36:39. The run summary lists zero molecular_edges, although the exported primary GraphML contains 1,142 unique edges after removal of self-loops. The accompanying script counts the edges directly and checks the overlap against the archived data.

The command python reproduce.py --figures regenerates the numerical results and Figures 4-7 when run in the extracted directory with the dependencies listed in the README. The inputs directory contains the graph extracts, centroid peaks with raw precursor metadata, selected MS1 profiles, parameter records and source hashes. The README also describes how to repeat the extraction from the original files.

The files graph_statistics.csv, matched_pairs.csv and ion_pairs.csv record the node counts, edge memberships and source-ion pairs, respectively. The two examples can be examined in partition_40618.csv and degrees_42501.csv. The counts in Table S4 are available in both_tolerances.csv. The per-feature files record eligibility, individual marker matches and signature status. For each region, additional_case_statistics.csv lists the representative IDs and the counts for the native and induced graphs.

The extracts allow the comparisons to be repeated on the archived graphs. Rebuilding the graphs requires the original inputs, CASCADE release and rule files. The downstream library and candidate searches fall outside the scope of these scripts.

### Supplementary references


1. Rossignol G, Muller X, Brunet TA, Bidault V, Hervieu V, Clement Y, Ayciriex S, Mabrut JY, Salvador A, Mohkam K (2024) Comprehensive bile acid pool analysis during ex-vivo liver perfusion in a porcine model of ischemia-reperfusion injury. Sci Rep 14:2384. doi:10.1038/s41598-024-52504-7.
2. Nothias L-F, Petras D, Schmid R, et al (2020) Feature-based molecular networking in the GNPS analysis environment. Nat Methods 17:905-908. doi:10.1038/s41592-020-0933-6.
3. Traag VA, Waltman L, van Eck NJ (2019) From Louvain to Leiden: guaranteeing well-connected communities. Sci Rep 9:5233. doi:10.1038/s41598-019-41695-z.
4. Ruttkies C, Schymanski EL, Wolf S, Hollender J, Neumann S (2016) MetFrag relaunched: incorporating strategies beyond in silico fragmentation. J Cheminform 8:3. doi:10.1186/s13321-016-0115-9.

5. Hsu FF, Turk J (2009) Electrospray ionization with low-energy collisionally activated dissociation tandem mass spectrometry of glycerophospholipids: mechanisms of fragmentation and structural characterization. J Chromatogr B 877:2673-2695. doi:10.1016/j.jchromb.2009.02.033.

6. Köfeler HC, Eichmann TO, Ahrends R, et al (2021) Quality control requirements for the correct annotation of lipidomics data. Nat Commun 12:4771. doi:10.1038/s41467-021-24984-y.

7. Babu AF, Koistinen VM, Turunen S, Solano-Aguilar G, Urban JF Jr, Zarei I, Hanhineva K (2022) Identification and distribution of sterols, bile acids, and acylcarnitines by LC-MS/MS in humans, mice, and pigs—a qualitative analysis. Metabolites 12:49. doi:10.3390/metabo12010049.

8. Yan X, Markey SP, Marupaka R, Dong Q, Cooper BT, Mirokhin YA, Wallace WE, Stein SE (2020) Mass spectral library of acylcarnitines derived from human urine. Anal Chem 92:6521-6528. doi:10.1021/acs.analchem.0c00129.

9. Keller BO, Sui J, Young AB, Whittal RM (2008) Interferences and contaminants encountered in modern mass spectrometry. Anal Chim Acta 627:71-81. https://doi.org/10.1016/j.aca.2008.04.043.
